# Repeated heatwave exposure increases thermal tolerance and modifies liver gene expression in a marine fish (*Lagodon rhomboides*)

**DOI:** 10.64898/2026.12.11.773231

**Authors:** Katherine M. Eaton, Abby L. Bednarski, James A. Stoeckel, Moisés A. Bernal

## Abstract

Acute ocean warming events, such as marine heatwaves, are increasing in frequency and intensity due to anthropogenic activities. These fast changes in temperature can directly influence metabolic processes of marine ectotherms. Acclimation represents one mechanism by which organisms may cope with rapid environmental change, as it allows them to modify their phenotype within a single generation, often conferring benefits under novel conditions. However, questions remain regarding whether acclimatory benefits are retained following repeated exposure to warming, as successive heatwaves can induce physiological damage. Here, we investigated whether acclimation provides benefits following exposure to repeated heatwaves in the pinfish (*Lagodon rhomboides*), exposing juveniles to either repeated heatwave conditions, a single heatwave, or control conditions for six months. Following the experiment, oxygen consumption, critical thermal maxima (CT_MAX_), and liver gene expression were evaluated across the different treatments. Fish exposed to repeated heatwaves showed lower metabolic demands along with changes in gene expression profiles at elevated temperatures, when compared to pinfish naïve to heatwave conditions. Repeated heatwave exposure also conferred a survival advantage, as fish in the repeated heatwave treatment had CT_MAX_ values 1.35°C higher than control fish. These results suggest that early-life exposure to temperature fluctuations can impact future performance, enhancing resilience under heatwave conditions. Overall, our findings suggest that acclimation can enable a broadly distributed marine species to cope with variable environmental conditions, and that some ectotherms can have acclimatory benefits following repeated heatwaves.

## 1.Introduction

Under global climate change, organisms are increasingly being faced with a dual threat, as both mean temperature conditions are changing and extreme climatic fluctuations are becoming more frequent (Frölicher et al., 2018; Oliver et al., 2018; IPCC, 2021; Smith et al., 2023). These changes are particularly noticeable in marine systems, where global sea surface temperatures have risen by nearly 1°C since 1850-1900 (IPCC, 2023), and marine heatwaves (MHWs) are increasing in both frequency and intensity (Frölicher et al., 2018; Oliver et al., 2018; Smith et al., 2023). These heatwaves can have severe consequences for marine ectotherms, which rely on the conditions of the surrounding environments for everyday processes. Previous studies have shown that exposure to elevated temperatures increases metabolic demands, leading to energetic challenges (Ege and Krogh, 1914; Fry and Hart, 1948; Pörtner, 2001; Lemoine and Burkepile, 2012). The latter can also compromise aspects of performance, including growth, development, swimming speed, behavior, and reproduction (Wood and McDonald, 1997; Munday et al., 2008; Alfonso et al., 2021). Therefore, it is essential to understand how individuals respond to temperature fluctuations, and if there are mechanisms by which organisms may compensate for the detrimental effects of warming.

While the negative influences of acute heat exposure are well-documented for marine organisms ranging from corals (Fordyce et al., 2019; Leggat et al., 2019; Marzonie et al., 2023) to fishes (Bernal et al., 2020; Eaton et al., 2022; Grimmelpont et al., 2023; Van Wert et al., 2024), fewer studies have focused on the physiological and molecular consequences of repeated heatwaves. Repeated exposure to stressful environments may prime individuals to perform better under future heat stress exposures (Guo et al., 2023), and prior exposure to heat stress can modify the timing and sensitivity of cellular heat shock response pathways (Hilker et al., 2016; Somero, 2020; Smith et al., 2023). Protective molecular chaperones and antioxidant enzymes may be “front-loaded” after an initial heat exposure, leading to more effective compensation during future warming events (Gleason and Burton, 2015; Somero, 2020; Georgoulis et al., 2021). However, this preconditioning response is context-dependent (Somero, 2020), and exposure to multiple heatwaves can have detrimental effects. For instance, the use of limited energy stores to prime the body for a future heat stress response may divert energy away from other essential processes, such as homeostasis, growth, immune function, and reproduction (Constantini et al., 2014; Bay and Palumbi, 2017; Hoffman et al., 2018). Ultimately, questions remain regarding the relative costs and benefits of acclimation to repeated heatwaves, particularly in non-model marine organisms.

The Gulf of Mexico (GOM) is a highly productive and biodiverse marine ecosystem in the western Atlantic (Fautin et al., 2010). Continually, MHWs have shown an increase in both duration and intensity in the region, and now the northern GOM experiences more than three heatwaves per year (Feng et al., 2023). In order to predict and mitigate the negative effects of MHWs in the northern GOM, previous work has focused on understanding the potential for acclimation or adaptation to extreme warming events in local species, including eastern oysters (*Crassostrea virginica*; Marshall et al., 2021), sheepshead minnows (*Cyprinodon variegatus*; Bennett and Beitinger, 1997), Atlantic stingrays (*Dasyatis sabina*; Fangue and Bennett, 2003), and pinfish (*Lagodon rhomboides*; Eaton et al., 2022; Eaton et al., 2025). Pinfish in particular are among the most abundant species found in seagrass beds of the northern GOM (Stallings and Koenig, 2011; Williford and Anderson, 2025). Larval and juvenile pinfish inhabit nearshore seagrass beds during the spring and summer months, and as they reach adulthood, they migrate to cooler, deeper offshore waters to reproduce (Caldwell, 1957; Darcy, 1985). This movement facilitates the transport of nutrients from highly productive inshore areas to oligotrophic offshore systems, allowing the pinfish to serve as a crucial link in marine food webs (Nelson et al., 2013). Pinfish are found from Maryland to Mexico, occupying a wide latitudinal gradient with varying environmental conditions (Darcy, 1985). Interestingly, though, mitochondrial sequence data indicates that they have relatively low genetic differentiation throughout their range (Eaton et al., 2025), suggesting that local adaptation is unlikely to be the major driver of environmental tolerance seen in this taxon. Thus, it is possible that phenotypic plasticity is one of the main mechanisms behind the broad environmental tolerance of the pinfish, which span temperate to tropical ecosystems. Prior work on this species has also shown evidence of physiological and molecular acclimation following an environmental change. In particular, a previous study showed that juvenile and adult pinfish exposed to a single simulated MHW (8-11 days) showed increases in metabolic demands and transcriptional changes in liver and muscle tissue, including upregulation of heat shock proteins and genes associated with cellular stress responses (Eaton et al., 2022). These observed changes speak to the capacity of the pinfish to undergo rapid phenotypic and molecular remodeling to adjust to novel environmental conditions. Another recent study found that pinfish from four different sites (North Carolina, Florida Keys, Alabama, and Texas) showed no significant variation in critical thermal maxima (CT_MAX_) when acclimated to common laboratory conditions (Eaton et al., 2025). These results highlight how the thermal environments experienced by the pinfish may play an important role in determining upper thermal tolerance (Eaton et al., 2025). Despite recent advances in our understanding of environmental influences on phenotypic variation in this species, question remain regarding whether repeated exposure to heatwave conditions elicits plastic molecular and physiological changes. Here, we aim to bridge this knowledge gap by evaluating if repeated heatwaves enhance physiological and molecular resilience through acclimation, or if recurrent cycles of acute warming are instead detrimental to the pinfish.

The main aim of this study was to evaluate if pinfish exposed to repeated MHWs exhibit physiological differences in upper thermal tolerance (i.e., CT_MAX_ and oxygen consumption) and molecular processes (i.e., liver gene expression), when compared to fish exposed to either a single acute warming event or stable thermal conditions. Specifically, we asked: 1) Are there differences in maximum thermal tolerance (CT_MAX_) and resting oxygen consumption between pinfish that have experienced repeated heatwave conditions and those that are naïve to thermal stressors? 2) Does exposure to repeated heatwave conditions elicit similar transcriptomic signatures as exposure to a single heatwave, or do repeated heatwave-exposed fish display unique molecular responses to thermal stressors? We hypothesize that pinfish have the capacity to increase their thermal tolerance and adjust physiological and molecular responses through beneficial acclimation. Here, we test this prediction by combining molecular and physiological data to comprehensively understand the potential for acclimation in response to repeated warming in the pinfish.

## 2. Methods

### 2.1 Sample collection

Young-of-the-year pinfish (approximate age: 2 months) were collected from seagrass beds adjacent to Orange Beach Boat Ramp (Orange Beach, Alabama, USA; 30.283 N, 87.555 W) via seine net in March 2024. Live pinfish were transported back to aquarium facilities at Auburn University (Auburn, Alabama, USA). Upon arrival, fish were housed individually in separate compartments of five independent recirculating aquarium systems (each system consisting of 16 compartments). Compartments within a recirculating system were separated by acrylic or mesh dividers, allowing each individual visual access to their neighbors to minimize potential stress associated with social isolation in this schooling species (Springer, 1957; Darcy, 1985). Prior to the experimental exposure, fish were acclimated to the aquaria for four weeks at a temperature of 23.5°C and a salinity of 28 ppt, mimicking typical seasonal conditions from the collection site (National Data Buoy Center [NDBC], 1971). During the acclimation period and throughout the subsequent experiment, all individuals were fed twice daily with marine fish flakes (Ocean Nutrition Prime Reef Flakes) and maintained on a 12:12 hour day:night photoperiod using LED strip lights.

All collections were carried out with the permission of the Alabama Department of Natural Resources (Permit #2022-11-02), and experimental activities were performed following the guidelines and permits of the Institutional Animal Care and Use Committee (IACUC) of Auburn University (Protocol #2023-5231).

### 2.2 Experimental design

The five recirculating systems were randomly assigned one of three temperature treatments: control, single heatwave, or multiple heatwaves, each of which was administered over 174 days (Fig. 1), with some slight staggering of start dates. Two independent systems were used for the multiple heatwave treatment, one was used exclusively for the control treatment, and one was used exclusively for the single heatwave treatment. The fifth system contained fish assigned to both the control and single heatwave treatments (applied as described below).

**Figure 1.**
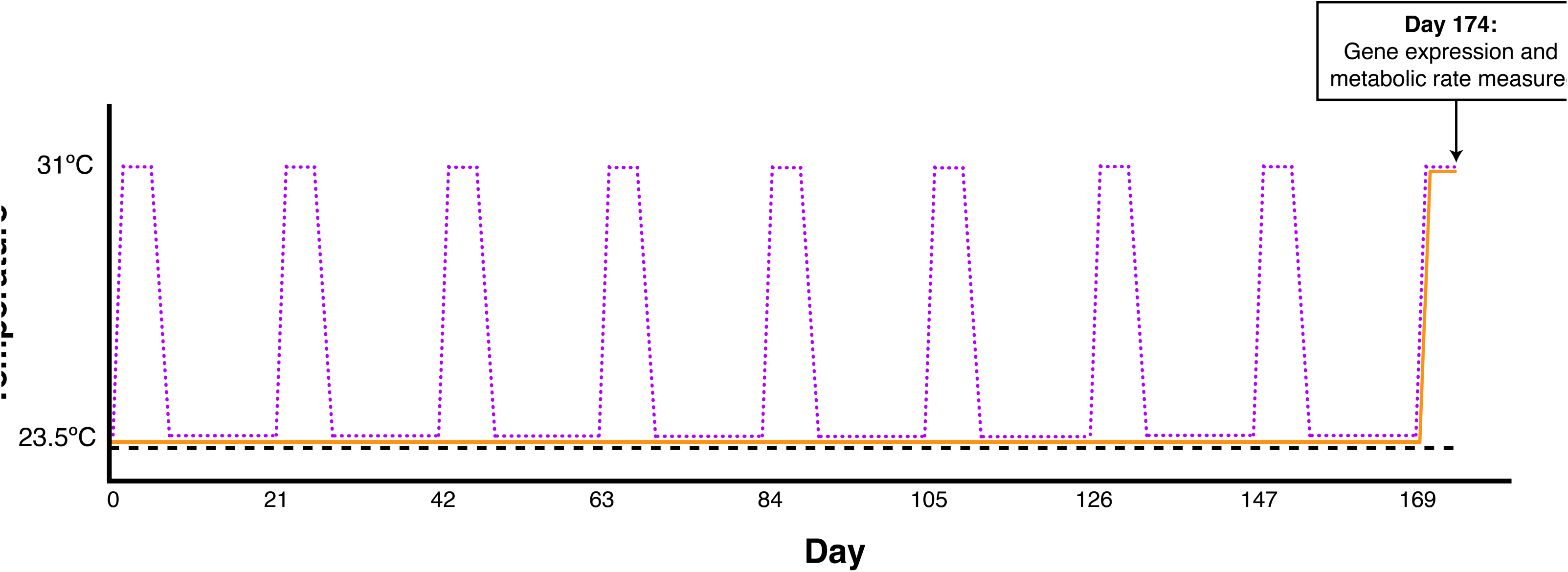
Experimental design of the exposure period. The exposure for the control treatment is shown by the dashed black line, the single heatwave treatment is shown by the solid orange line, and the multiple heatwave treatment is shown by the dotted purple line.

Control individuals were maintained at 23.5°C (“control temperature”) for the entirety of the experiment. Single heatwave individuals were maintained at the control temperature for the first 169 days and then subjected to a five-day simulated heatwave at 31°C (“heatwave temperature”) directly prior to sampling. For the singular recirculating system that contained both control and single heatwave-exposed fish, we sampled all control fish (n = 12) at the control temperature first, and then subsequently applied a five-day heatwave treatment to the remaining individuals (n = 4). Space considerations necessitated this approach, as we aimed to ensure that each treatment was replicated across multiple independent recirculating aquarium systems. Finally, fish in the multiple heatwave treatment were cycled through repeated heatwave conditions over the course of the 174 days of exposure. Specifically, they experienced five days at 31°C followed by 16-17 days at 23.5°C, a cycle which was repeated eight times over the course of the experimental exposure, concluding with five days at 31°C directly prior to sampling (i.e., nine total heatwaves; Fig. 1). Control and heatwave temperatures were selected based on historical temperature data from the collection site (National Data Buoy Center, 1971). The control temperature (23.5°C) is slightly below the average springtime temperature at the collection site from 2011-2020 (24.6°C; National Data Buoy Center, 1971). The heatwave temperature (31°C) reflects the 90th percentile of recorded summer temperatures at the collection site from 2011-2020 (30.8°C; National Data Buoy Center, 1971). Therefore, the selected heatwave conditions correspond to an ecologically relevant thermal stressor which may be encountered by juvenile pinfish during a typical summer in the Northern GOM. Moreover, based on the proximity of the heatwave temperature to previous estimates of the maximum thermal tolerance of the pinfish (35°C; Eaton et al., 2025), we predict that the selected heatwave temperature is within the range of sublethal stress for the species. For individuals experiencing heatwaves, water temperatures were changed at a rate of 0.5-0.67°C/hour, which is within the range of recorded hourly temperature fluctuations at the collection site (National Data Buoy Center, 1971).

At the end of the 174-day exposure, 10 fish per treatment were euthanized via rapid cervical transection, for use in transcriptomic analyses. Samples were weighed and standard length was measure. Liver tissue from each fish was dissected and preserved in 500 μL of DNA/RNAShield (Zymo). Control treatment fish were sampled at the control temperature (23.5°C), whereas single and multiple heatwave treatment fish were sampled on the fifth day of exposure to a 31°C heatwave. Concurrently, 11 additional fish from the control treatment and 14 additional fish from the multiple heatwave treatment were used for measurements of oxygen consumption and CT_MAX_.

### 2.3 Oxygen consumption

We assessed mass-specific oxygen consumption (MO_2_) for fish in the control (n = 11) and multiple heatwave (n = 14) treatments through automated intermittent respirometry, using the Loligo fiber optic respirometry system with AutoResp^TM^ software (v. 3). While our initial intention was to also measure MO_2_ for single heatwave-exposed individuals, a tropical storm affected the power supply of the facilities while respirometry measurements were taking place for these individuals, and we were unable to collect any usable physiological data.

Prior to MO_2_ measurement, individuals were fasted for 24 hours to ensure that animals were in a post-absorptive state. Each fish was placed in a 0.6 L acrylic chamber, which was submerged in a 300 L trough containing water maintained at 22-23°C and 28-30 ppt salinity. The mean ratio of chamber volume (mL) to fish wet mass (g) was 64.348 (± 8.64, S.D.), which falls near the recommended range of 20-50 (Svendsen et al., 2016). Each trough held a maximum of eight acrylic chambers. Each respirometry run allowed 4-7 pinfish to be simultaneously measured in individual acrylic chambers, while one chamber was kept empty to quantify background microbial respiration. Acrylic chambers were each equipped with two pumps: a flush pump that circulated newly oxygenated water into the chamber, and a recirculating pump that maintained water circulation in the chamber when the flush pump was turned off. A flow-through oxygen sensor to measure dissolved oxygen content was placed in the recirculating loop. Sensors were calibrated using two points (100% and 0% air saturation). The intermittent respirometry conditions followed an eight-minute flush phase (where fully oxygenated water is cycled into the chamber), a one-minute waiting period (where the flush pump turns off, and dissolved oxygen content within the chamber begins to decline), and a three-to-four-minute measurement phase (in which the flush pump remains off, and oxygen content declines linearly). During the measurement phase, oxygen content was measured every second. Raw estimates of mass-specific oxygen consumption were calculated as: MO_2_ (mg O_2_ kg^-1^ h^-1^) = V([O_2_]t_0_ -[O_2_]t_1_)/(t*WW), where [O2]t_0_ is the oxygen concentration at time point zero (in mg O_2_ L^-1^), [O_2_]t_1_ is the oxygen concentration at time point one (in mg O_2_ L^-1^), t is the time (in hours) between time point zero and time point one, V is the respirometer volume (in L, adjusted for fish displacement) and WW is the wet weight of the fish (in kg). The flush, wait, and measurement times were selected to ensure that oxygen content in chambers never dropped below 80% of full saturation, and that each flush cycle resulted in full re-oxygenation of each chamber to approximately 100% saturation. Microbial control chambers were set to slightly different cycling parameters (8 minutes flush, 1 minute wait, 21 minutes measure) to increase detection sensitivity of the lower rates of microbial respiration. Dissolved oxygen measurements were temperature compensated via temperature probes paired with Witrox 4 oxygen meters and AutoResp^TM^ software (v. 3).

Fish (7.4-12.0 g wet weight) were placed in acrylic chambers and allowed to acclimate to respirometer cycling conditions overnight. Mean fish mass did not significantly differ by treatment (mean mass Control = 9.46 g, mean mass Multiple Heatwave = 9.70 g, two-sample t-test p = 0.66). The morning following overnight acclimation, at 09:00 (2 hours after lights were turned on), we began a 2°C/hr temperature ramp, to generate a thermal performance curve. Water temperature was increased consistently every hour until each fish displayed a sustained loss of equilibrium (LOE) for a minimum of 10 seconds. LOE is identified as consistent uncontrolled swimming behavior, which occurs as normal physiological function declines (Desforges et al., 2023). It is commonly used as a CT_MAX_ endpoint, representing the temperature at which an organism loses the ability to escape from harmful conditions (Becker and Genoway, 1979; Beitinger et al., 2000; Desforges et al., 2023). When an individual showed LOE, the water temperature was recorded as their CT_MAX_. The fish was then removed from their chamber, euthanized by cervical transection, weighed, and measured.

For analysis of oxygen consumption data, we first estimated background microbial oxygen consumption for each respirometry run during the temperature ramping period. Briefly, we fit an exponential trendline in Microsoft Excel to the raw MO_2_ values calculated during the temperature ramp in the control chambers. The trendline did not include raw MO_2_ values where the coefficient of determination (R^2^) for the relationship between oxygen decline and time was < 0.80, as these were considered unreliable. For each run, this yielded an equation which could be used to estimate the amount of microbial respiration per acrylic chamber at any given time point during the measurement period. We then used these equations to correct raw fish oxygen consumption measurements, by subtracting estimated microbial oxygen consumption per chamber from the initial raw oxygen consumption measurements. Corrected oxygen consumption measurements for each fish were used in downstream statistical analyses. All measures of fish oxygen consumption used in downstream analyses had an R^2^ > 0.90 between oxygen decline and time.

A mixed effects generalized additive model (GAM) was used to analyze oxygen consumption as a function of temperature and treatment, using the package mgcv v. 1.9-3 (Wood, 2011) in R v. 4.4.1 (R Core Team, 2024). We included a fixed effect of treatment, as well as treatment-specific smooths of temperature and a random smooth for each individual (to account for repeated measures within a single organism). To test for overall differences in curve shape between treatments, we compared the full model (with treatment-specific temperature smooths) to a reduced model (with a common temperature smooth shared across treatments) using a likelihood ratio test. We also examined the temperatures at which the treatment-specific smooths diverged, by calculating the pointwise differences between predicted curves. Temperatures where the 95% confidence interval of the difference between the two curves excluded zero were interpreted as significant temperature effects.

We also assessed CT_MAX_ to determine if upper thermal tolerance differed in response to repeated heatwaves. We used a general linear model with treatment as the independent variable and CT_MAX_ as the dependent variable to determine if there was a significant difference in CT_MAX_ by treatment.

### 2.4 Liver gene expression

We extracted total RNA from the liver tissue of control (n = 10), single heatwave (n = 10), and multiple heatwave (n = 7) individuals, using the Zymo Quick-RNA MiniPrep Plus Kit following the manufacturer’s protocol. For the multiple heatwave group, issues with temperature control in one of the aquarium systems precluded the collection of three individuals (hence the difference in sample sizes among treatments). These issues were confined to the multiple heatwave treatment and did not impact any individuals used in the respirometry assay. RNA was quantified using the Qubit RNA BR Assay Kit with a Qubit 4 Fluorometer (Invitrogen). Extract quality was checked visually on a 1% agarose gel, and purity was verified using a NanoDrop One spectrophotometer (ThermoFisher Scientific). Total RNA was sent to the University of Texas at Austin Genomic Sequencing and Analysis Facility for Tag-Seq library preparation and sequencing on an Illumina NovaSeq 6000 (following Meyer et al., 2011). Tag-Seq is an efficient, low-cost alternative to traditional RNA-Seq, which can provide similar or even higher resolution for differential gene expression analyses (Lohman et al., 2016).

Tag-Seq yielded 100-bp single-end Illumina reads which were trimmed using cutadapt (v. 4.9; Martin, 2011) and mapped to the *L. rhomboides* transcriptome (Eaton et al., 2022; NCBI Accession #SAMN22811517) with bowtie2 (v. 2.4.2; Langmead and Salzberg, 2012). We then used custom perl scripts to count and compile read counts for each transcript in each sample and generated a single table of read counts for downstream analyses. A detailed overview of the read-processing pipeline, as well as all custom scripts, is available at: https://github.com/z0on/tag-based_RNAseq.

The annotation of the pinfish transcriptome (Eaton et al., 2022) was improved using newly available transcript sequences from the *Acanthopagrus latus* (GCF_904848185.1) and *Sparus aurata* (GCF_900880675.1) genomes. Briefly, we searched transcripts from the *L. rhomboides* transcriptome against known transcript sequences from the *S. aurata* genome using the program BLAST+ (v. 2.13.0; Altschul et al., 1990; Camacho et al., 2009) with a minimum e-value threshold of 1e-10. We filtered matching results, retaining the highest-quality match for each transcript based on bit-score, while also removing any matches with percent identity < 75% or query sequence coverage < 30%. Transcripts which did not have a high-quality match against the *S. aurata* database were then searched against the *A. latus* database following the same parameters. Finally, remaining unannotated transcripts were searched against the UniProt Swiss-Prot protein database using the same parameters.

Differential gene expression was assessed using DESeq2 (v. 1.44.0; Love et al., 2014) in R (v. 4.4.1; R Core Team, 2024). We examined sample-to-sample distances using a variance stabilizing transformation of the raw expression data, which revealed a single outlier sample (control group) which was removed from further analyses. In gene expression analyses, such outliers could correspond to samples with abnormal efficacies of library preparation and sequencing, which could lead to a bias in the interpretation of the results. We then used the Wald test to identify differentially expressed genes (DEGs) among pairwise comparisons of treatments, while controlling for fish mass and tank position. DEGs for multiple vs. control, single vs. control, and single vs. multiple were identified as those with an adjusted p-value < 0.05 after Benjamini-Hochberg correction.

For each of the pairwise comparisons, we used a Mann-Whitney U test to identify Gene Ontology (GO) categories that were significantly enriched with up- or downregulated genes, based on the log2fold change in expression (Wright et al., 2015). Significantly enriched GO categories were identified as those with a false discovery rate < 0.05.

Modules of co-expressed genes were identified using a weighted gene co-expression network analysis (from the R package WGCNA v. 1.73; Langfelder and Horvath, 2008; 2012) in R v. 4.4.1 (R Core Team, 2024). To ensure that results were not affected by genes with very low expression, genes with <10 reads across more than 50% of samples were filtered out. The filtered count data were normalized using the variance stabilizing transformation in DESeq2 (Love et al., 2014). Using the normalized count data, we assessed the soft thresholding power and chose a value of 10 to approximate a scale free topology. Using the one-step ‘blockwiseModules’ function for network construction and module detection, we calculated a signed correlation network adjacency based on Pearson correlation, which was then transformed into a signed topological overlap matrix. From this matrix, genes were hierarchically clustered using average linking, and modules of similarly expressed genes were identified using the Dynamic Hybrid tree cut, specifying a minimum module size of at least 30 genes. Finally, highly correlated modules (similarity > 75%) were merged, and module eigengene values were calculated. The ‘moduleTraitCor’ function in WGCNA was used to identify modules which were highly correlated with temperature treatments, tank position in the aquarium, and fish weight. We identified significant treatment-associated modules as those with a p-value < 0.05 for one or more experimental treatment, based on the ‘corPvalueStudent’ WGCNA function. We subsequently filtered these treatment-associated modules to remove any which also showed a significant association with tank position or weight, to ensure that these effects did not bias further analyses. Finally, to understand the function of the significant modules, we assessed GO term enrichment using Fisher’s exact test, comparing the GO categories present in each module to GO categories across the entire set of genes used in network construction (Wright et al., 2015).

## 3. Results

### 3.1 Mortality, oxygen consumption, and CT_MAX_

We observed minimal experiment-related mortality over the course of the six-month experiment, with only a single observed mortality event in the multiple heatwave treatment (and none in the single heatwave or control treatments). This corresponds to overall per-treatment mortality rates of 0 for single heatwave and control treatments, and 0.031 for the multiple heatwave treatment. Fisher’s exact test revealed no significant difference in mortality among treatment groups (p = 1). We additionally euthanized two other individuals prior to the end of the experiment (one from the single heatwave treatment, and one from the control treatment). These two additional mortalities were due to injuries sustained by the fish, and were unrelated to experimental treatment, and hence, these individuals were not included in our experiment-related mortality analysis.

The estimated mass-specific oxygen consumption (MO_2_) rates for fish in the control and multiple heatwave treatments are shown in Figure 2a. The shape of the oxygen consumption curve differed significantly between treatments (likelihood ratio test, χ^2^ = 52005, df ≈ 9, p = 0.0019). Predicted smooths indicated that oxygen consumption increased with temperature in both groups, but with treatment-specific patterns (Fig. 2a), as the control treatment had significantly higher oxygen consumption than the multiple heatwave treatment at temperatures ≥ 33°C (Fig. 2a).

**Figure 2.**
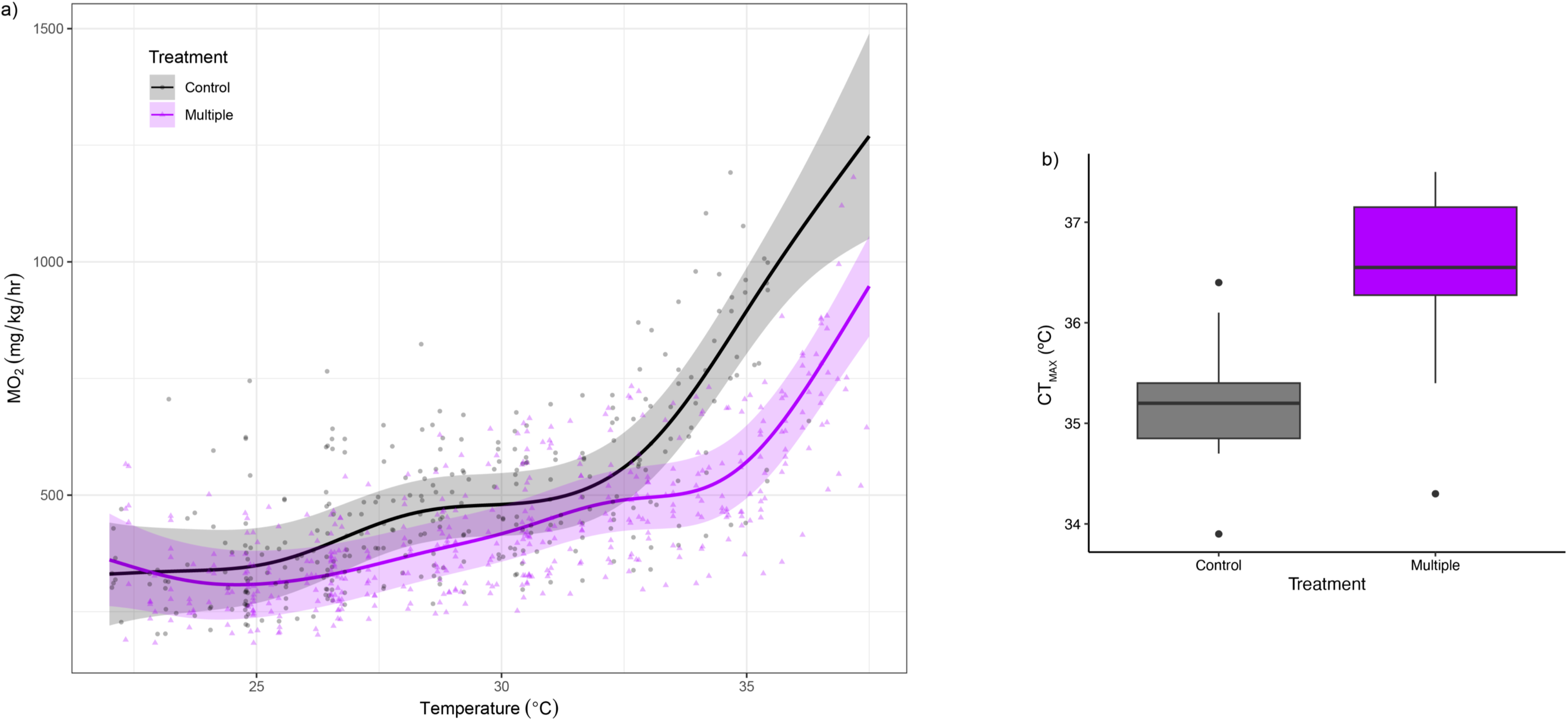
a) Effect of temperature on resting oxygen consumption for pinfish in the control treatment (gray circles) and multiple heatwave treatment (pink triangles). Dark solid black and purple lines show the estimated thermal performance curves for the control and multiple heatwave treatments, respectively. Thermal performance curves are bounded by the estimated 95% confidence interval. b) Boxplot displaying the measured CT_MAX_ values for pinfish in the control treatment (gray) and the multiple heatwave treatment (purple).

Furthermore, pinfish in the multiple heatwave treatment had significantly higher CT_MAX_ than fish in the control group (Fig. 2b). On average, pinfish in the multiple heatwave group had a 1.35°C higher CT_MAX_ than fish in the control group (0.68-2.02°C 95% C.I., p < 0.001, R^2^ = 0.41). While the average CT_MAX_ for the control group was 35.18°C, the multiple heatwave group had an average CT_MAX_ of 36.53°C.

### 3.2 Liver gene expression

Tag-Seq resulted in an average of 7,134,273.5 reads per sample (±1,234,579 reads, S.D.). After removal of PCR duplicates and adapter trimming, we retained an average of 6,111,076 reads per sample (±1,087,451 reads, S.D.), corresponding to 568,650,052 bp of sequence data per sample (±100,101,747 bp, S.D.). The average read mapping rate to the pinfish transcriptome was 95.01%.

A total of 747 genes showed significantly different expression among two or more treatments. The number of DEGs for each pairwise comparison of treatments is shown in Table 1, and the number of shared and unique DEGs among different pairwise comparisons is shown with a Venn diagram in Figure 3. Generally, the majority of DEGs that were identified were associated with sampling temperature (i.e., comparing multiple to control and single to control).

**Table 1.**
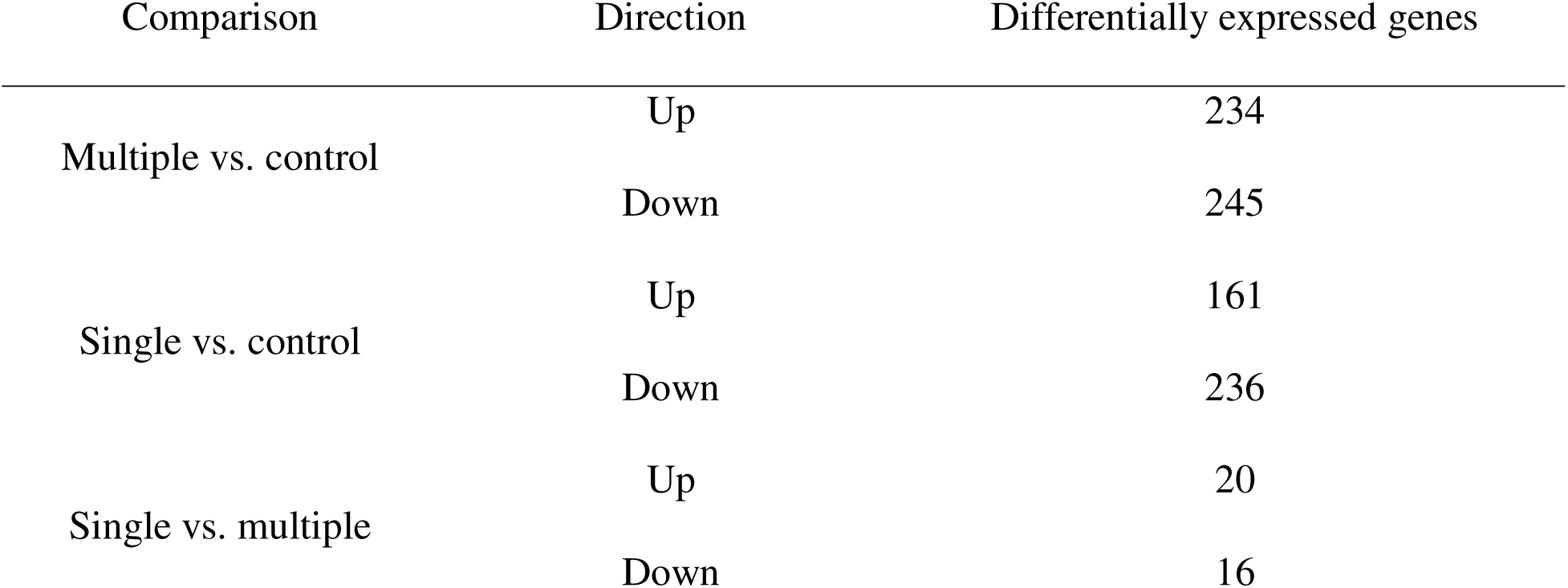
Number of significantly differentially expressed genes (p-adj < 0.05) for each pairwise.

**Figure 3.**
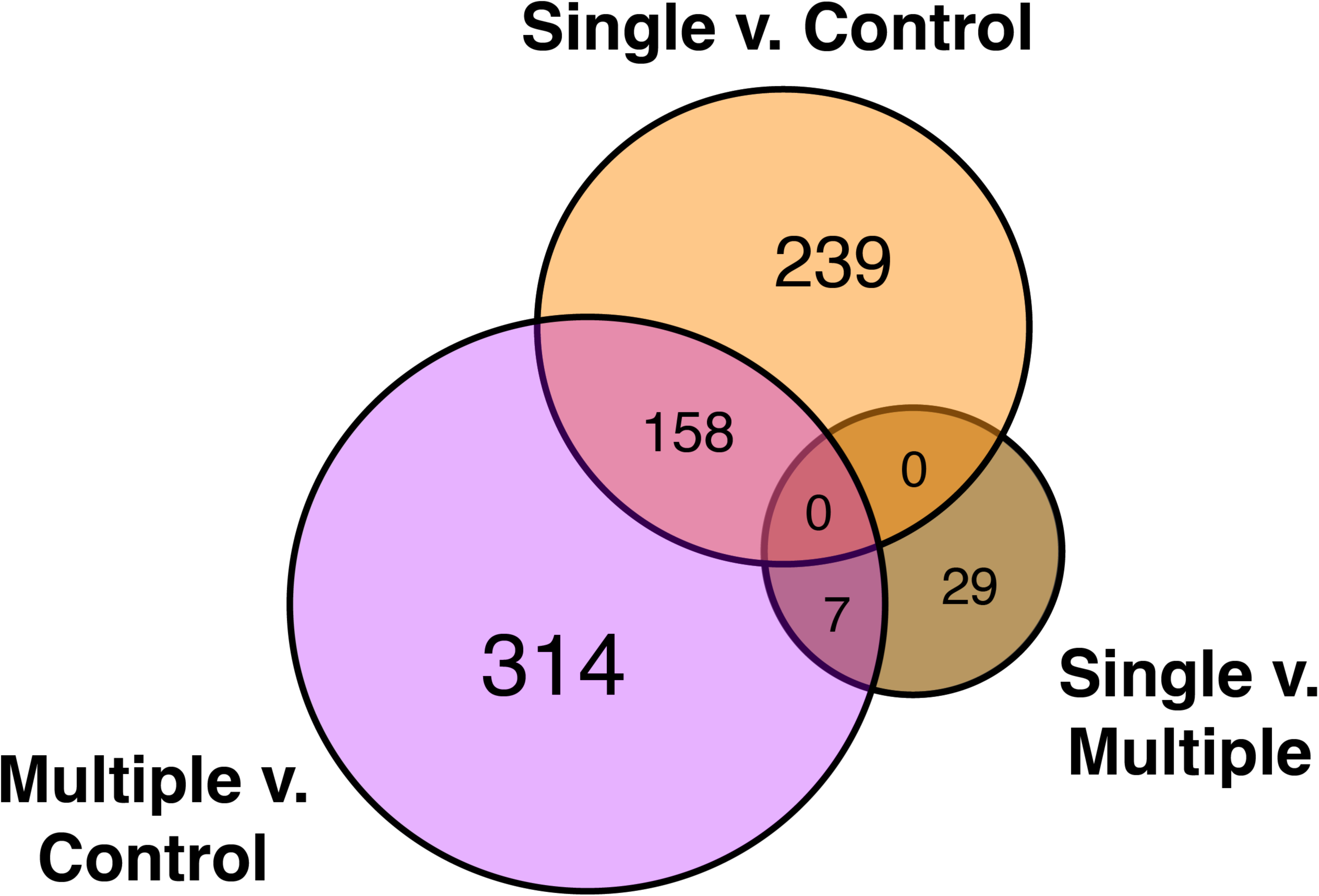
Venn diagram showing the number of unique and shared differentially expressed genes for each of the pairwise comparisons of treatments.

The DEGs that represent a conserved response to heatwave exposure were identified by focusing on shared expression patterns in pinfish under heat stress (i.e., genes common to single vs. control and multiple vs. control comparisons, 158 genes (Fig. 3)). There were significant differences in expression patterns of genes associated with protein folding and molecular chaperone activity in heatwave conditions (e.g., upregulation of *hsp90ab1*, *cct5*, downregulation of *dnajc3*; Du et al., 2008; Sergeeva et al., 2013; Jennings et al., 2021). Genes involved in growth factor signaling and its modulation were also consistently upregulated at heatwave temperatures (e.g., *fgf18*, *igfbp7*; Ohbayashi et al, 2002; Zhang et al., 2022). Conversely, genes associated with RNA processing (e.g., *sart1*, *xpo5*, *srrm1*; Lin et al., 2015; Wang et al., 2020; Altay et al., 2025) and cell cycle regulation (e.g., *dyrk1a*, *ccnd2*; Thompson et al., 2015; Feng et al., 2022) were downregulated under heatwave conditions. Notably, the most strongly downregulated DEG shared among fish at warm conditions was hemoglobin subunit alpha 1 (*hba1*), a member of the alpha-globin gene family that plays a critical role in heme binding and oxygen transport (Perutz, 1970; Fabry et al., 1996).

When comparing individuals exposed to repeated heatwaves to control individuals, we identified 479 DEGs (234 upregulated and 245 downregulated). Because the multiple heatwave and control treatments differed in both developmental history (i.e., prior heatwave exposure) and sampling temperature, this comparison reflects thermal history, sampling temperature, and/or the interaction between these two factors. The GO enrichment analysis revealed downregulated genes in the multiple heatwave treatment were associated with oxygen transport, with enrichment of GO terms such as “oxygen carrier activity,” “oxygen binding,” and “hemoglobin complex.” In contrast, upregulated genes in the multiple heatwave treatment were enriched for cell-cell adhesion processes, such as “anchoring junction” and “adherens junction,” suggesting membrane remodeling.

Repeated heatwave exposure was also associated with shifts in immune and metabolic function. Several immune-related genes were downregulated (e.g., *rbl*, *c7*, *ctrp9*; Zhang et al., 2018; Ellsworth et al., 2024; Li et al., 2025), alongside genes involved in fatty acid β oxidation (e.g., *decr1*, *acbd5*, *acad9*; Miinalainen et al., 2009; Yagita et al., 2017; Xia et al., 2021). In contrast, upregulation was observed for genes associated with oxidative phosphorylation and the electron transport chain (e.g., *cox6a*, *coa1*, *ndufa11*; Quintens et al., 2013; Ghosh et al., 2024; Chai et al., 2025), lipid turnover (e.g., *cyp7a1*, *mboat2*, *aup1*; Zhang et al., 2009a; Yu et al., 2024; Xu et al., 2025), glycolytic metabolism (e.g., *tpi1*, *gadph*; Hrizo et al., 2013; Talwar et al., 2023), and mitochondrial translation machinery (e.g., *mrps6*, *mrpl42*; Lin et al., 2023; Zhang et al., 2025). Finally, genes involved in reactive oxygen species (ROS) regulation also showed differential expression specifically among multiple heatwave-exposed fish, including upregulation of *phgpx* (phospholipid-hydroperoxide-glutathione-peroxidase; Mendieta-Serrano et al., 2015) and downregulation of *xdh* (xanthine-dehydrogenase; Kusano et al., 2019).

Comparison of single heatwave individuals to control individuals identified 397 DEGs (161 upregulated and 236 downregulated). The GO enrichment analysis revealed underrepresentation of categories associated with neurotransmission and neuronal signaling (e.g., “synaptic membrane,” “ionotropic glutamate receptor complex,” and “presynaptic active zone cytoplasmic component”) in single heatwave individuals. Consistent with this pattern, *vwc2l* (von Willebrand factor C domain containing 2-like) was among the most highly downregulated genes in single heatwave individuals. This gene has been shown to regulate neuronal differentiation via BMP/Activin signaling in mice (Almehmadi et al., 2018). Continually, single heatwave individuals exhibited upregulation of genes involved in cell signaling, including Rho GTPase-mediated signaling (e.g., *rock2*, *ripor1*; Zhang et al., 2009b; Mardakheh et al., 2016) and PH domain-mediated signaling (e.g., *pheta1*, *phlpp2*; Ates et al., 2020; Yan et al., 2021). Genes associated with lipid metabolism such as *sgms1*, *fabp1*, and *elovl7* (sphingolipid synthesis, fatty acid transport, and fatty acid elongation; Wittmann et al., 2016; Mukai et al., 2017; Shi et al., 2019) were downregulated when compared to control fish.

Comparing expression patterns between the multiple and single heatwave group allowed us to identify genes associated with repeated heatwave exposure under a common sampling temperature. The GO analysis revealed that terms related to neurotransmission and nervous system function (e.g., “excitatory synapse,” “glutamate receptor activity,” and “synaptic transmission, glutamatergic”) were downregulated in the single heatwave group relative to multiple heatwave individuals. Further, 36 DEGs (20 upregulated and 16 downregulated) spanned diverse functional groups, including transcription factors (e.g., *tfap2b*; Ikram et al., 2016) and transport proteins (e.g., *cnnm1*, *slc35b1*; Chen et al., 2020; Schwarzbaum et al., 2022). Most notably, catalase (*cat*) was significantly upregulated in individuals in the multiple heatwave treatment. Given its role in mitigating oxidative damage (Alfonso-Prieto et al., 2009; Kumari et al., 2014), this upregulation suggests that repeated heatwave exposure enhances antioxidant capacity during subsequent heatwave conditions relative to naïve individuals.

### 3.3 Gene network analyses

WGCNA analyses identified a total of 37 modules of co-expressed genes, ranging in size from 48 to 1,023 genes. After removing modules significantly associated with tank position or weight, 13 modules had expression patterns that were significantly correlated with sampling temperature, developmental heatwave exposure, or a combination of the two. A summary of the treatment-associated modules can be found in Table S1.

Nine significant modules were exclusively associated with sampling temperature, highlighting differences in average expression between the control group and the two heatwave treatments. For example, module ‘lightgreen’ (183 genes) showed higher average expression in the heatwave treatments (sampled at 31°C; Fig. 4a) as compared to the control, showing enrichment for GO terms associated with cellular respiration and ATP synthesis (e.g., “ATP biosynthetic process”, “electron transport activity”; Table S1, Fig. 4). Other modules exclusively associated with sampling temperature included module ‘darkgreen’ (131 genes, enriched for nervous system-associated GO terms and downregulated at high temperatures) and module ‘blue’ (930 genes, enriched for mRNA processing-associated GO terms and downregulated at high temperatures).

**Figure 4.**
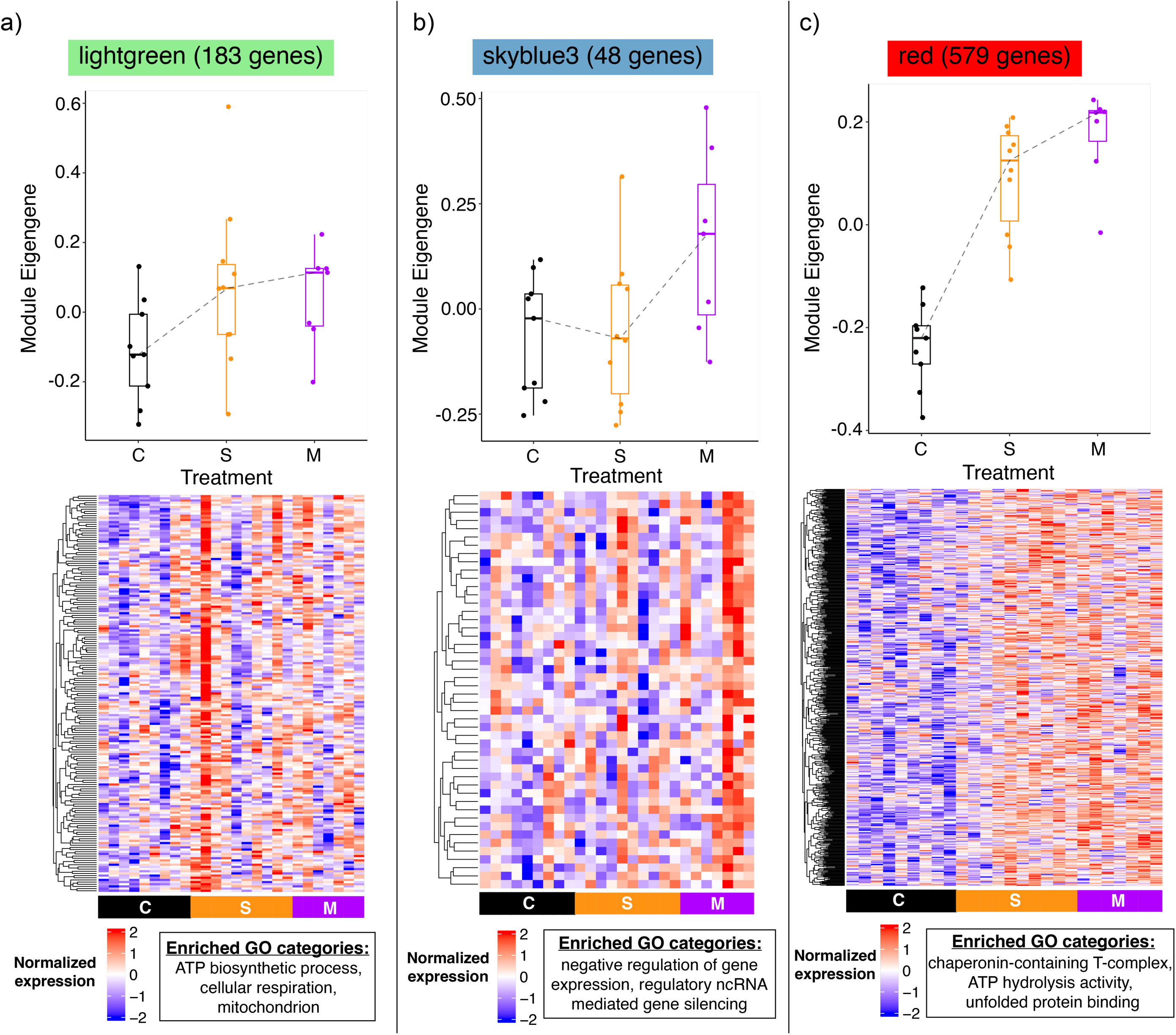
Visualization of selected WGCNA modules. For each module, we plotted average module eigengene expression for samples in the control (black), single heatwave (orange), and multiple heatwave (purple) treatments on a boxplot. We also plotted normalized gene expression values on a heatmap for each gene belonging to the module (y-axis) in each sample (x-axis). Darker blues indicate lower expression levels for a particular gene, and brighter reds indicate higher expression levels for a particular gene. (a) The lightgreen module, which was significantly associated with sampling temperature. (b) The skyblue3 module, which was significantly associated with developmental heatwave exposure. (c) The red module, which was significantly associated with both sampling temperature and developmental heatwave exposure.

Only one module was significantly associated with multiple heatwave exposure (‘skyblue3’, 48 genes). Average expression of genes in this module was heightened in multiple heatwave-exposed fish, as compared to single heatwave and control fish, indicating that prior exposure to heatwave conditions increased expression of these genes (Fig. 4b). Genes in this module were enriched for GO terms such as “negative regulation of gene expression” and “negative regulation of metabolic process.”

Three modules were significantly associated with both prior heatwave exposure and sampling temperature: ‘darkturquoise’ (123 genes), ‘yellow’ (607 genes), and ‘red’ (579 genes). The ‘darkturquoise’ module was not enriched for any GO terms. The ‘yellow’ module, which showed diminished expression at elevated temperatures and under prior heatwave exposure, was enriched for two GO terms: “mitotic cell cycle phase transition” and “molecular function regulator activity.” The ‘red’ module showed the opposite expression patterns of the ‘yellow’ module, with average module gene expression increasing at elevated temperatures and under prior heatwave exposure (Fig. 4c). This module was enriched for three GO terms: “chaperonin-containing T-complex,” “unfolded protein binding,” and “ATP hydrolysis activity.”

## 4. Discussion

Acute changes in temperature, such as MHWs, are becoming increasingly common under global climate change. However, for most non-model marine organisms, the effects of exposure to repeated cycles of warming remain poorly characterized. While phenotypic plasticity is known to be a powerful mechanism by which organisms can respond to rapid environmental changes, questions remain in regard to whether plasticity confers benefits following repeated exposures to stressors. Here, we evaluated if exposure to multiple successive heatwaves led to physiological and molecular changes that could enhance future responses to warming, or if repeated MHWs instead lead to physiological and molecular challenges, using the pinfish as a model system. The results of this study indicate that ∼6 months of prior exposure to repeated MHWs provides physiological benefits under warm temperatures, in the form of higher CT_MAX_ and lower oxygen consumption above 30°C. Repeated warming also led to molecular reprogramming of the liver, where repeated heatwave-exposed fish showed activation of protective protein-folding mechanisms and oxidative damage mitigation pathways. Ultimately, this work increases our understanding of the acclimatory benefits that can occur following repeated heatwaves, and sheds light on the future persistence of coastal organisms under environmental change.

### 4.1 Prior heatwave exposure leads to benefits under future elevated temperatures

Thermal performance curves generated for individuals in the control and multiple heatwave groups show a pattern of exponential increases in oxygen demand with exposure to increased temperature, which aligns with existing expectations for ectotherms (Gillooly et al., 2001). Comparing the thermal performance curve of the control group to that of the multiple heatwave group, we found that multiple heatwave-exposed fish generally tended to have lower respiration rates, with this difference becoming particularly pronounced at extreme temperatures (i.e., >33°C). Such a response may reduce energy maintenance costs and preserve aerobic capacity during times of thermal stress, providing a physiological advantage, particularly under repeated heatwave conditions. Consistent with this interpretation, multiple heatwave-exposed pinfish showed a nearly 1.5°C increase in their upper thermal limit, relative to control fish. Together, these results suggest that previous exposure to repeated heatwaves may enhance upper thermal tolerance while reducing resting metabolic demands.

Due to technical limitations, we were unable to generate thermal performance curves or collect CT_MAX_ data for fish in the single heatwave treatment. Therefore, it is unclear whether the changes in oxygen consumption and upper thermal tolerance seen in the multiple heatwave group are due to repeated exposure to prior heatwaves, or simply the difference in acclimation temperature. More specifically, because multiple heatwave fish were held at 31°C for the 5 days directly prior to physiological measurements, and control fish were maintained at 23.5°C for the same 5-day period, we are unable to disentangle the effects of previous heatwave exposure from the effects of short-term acclimation. Despite this limitation, our work suggests that the thermal tolerance of the pinfish is strongly influenced by environmental factors. This finding aligns strongly with previous work in this system, which also showed that acclimation of individuals from localities with distinct thermal regimes (e.g., Texas, Alabama, Florida, and North Carolina) to common conditions resulted in similar CT_MAX_ values (Eaton et al., 2025). Acclimation temperature has also been previously reported to impact CT_MAX_ in several species of marine fishes, including Atlantic herring (*Clupea harengus*; Moyano et al., 2017), longjaw mudsucker (*Gillichthys mirabilis*; Logan and Somero, 2010), and gray snapper (*Lutjanus griseus*; Strader et al., 2023).

Repeated thermal stress has been thought to deplete energy reserves or limit an organism’s ability to respond to future warming conditions (Bay and Palumbi, 2017; Xiao and Wang, 2025). For example, the synthesis and maintenance of heat shock proteins can inflict high energetic costs by requiring substantial cellular resources and diverting energy away from other essential processes (Feder and Hofmann, 1999; Sørensen et al., 2003). Nevertheless, pinfish exposed to multiple MHWs exhibited increased CT_MAX_ and reduced metabolic rates at elevated temperatures, suggesting that repeated thermal exposure did not diminish their capacity for enhanced thermal tolerance. Instead, our findings suggest that repeated heatwave exposure can lead to beneficial acclimation despite the energetic demands typically associated with repeated stress responses.

### 4.2 General molecular response to warming

Our results demonstrate that pathways related to protein regulation may be simultaneously upregulated and downregulated under warming, regardless of prior exposure to MHWs. This finding is somewhat different from the results of a previous study on acute MHW exposure in juvenile pinfish, where heat-shock proteins were mostly upregulated in liver and muscle tissues under warming (Eaton et al., 2022). A direct comparison of the present study with that of Eaton et al. (2022) is somewhat challenging, due to experimental differences in exposure scheme (including differences in heating rate, MHW temperature, and other parameters; Eaton et al., 2022). However, major changes in protein regulation are relatively concordant with their prior results. The up- and down-regulation of heat-shock proteins could be associated with the relatively long duration of heat exposure, as longer period of warming may induce molecular changes to conserve energy and prevent over-production of metabolically costly heat shock proteins. The changes in protein homeostasis pathways seen here suggest that the cellular response to heat stress may lead to downregulation of energy-demanding pathways in order to prioritize critical cellular defense mechanisms (Guppy and Withers, 1999; Somero, 2020). This has been previously reported for coral reef fishes exposed to long-term warming in the wild, where heat-shock proteins were mostly activated during initial stages of warming (Bernal et al., 2020).

Additionally, we observed suppression of cell cycle-related genes, indicating the potential for energy regulation during thermal stress. By suppressing energetically costly processes such as cell proliferation and replication, individuals may redirect energy reserves towards essential maintenance functions. Suppression of cell division and replication pathways at elevated temperatures has been previously documented in pinfish (Eaton et al., 2022), gobies (*Gillichthys mirabilis*; Logan and Somero, 2011), and rainbow trout (*Oncorhynchus mykiss*; Bari et al., 2025). This appears to possibly represent a broad stress response mechanism across teleosts.

While pinfish showed increased oxygen consumption with warming, there was significant downregulation of *hba1*, a gene essential for oxygen transport. This is contrary to our expectations, as previous studies have shown increased expression of *hba1* with warming and increases in metabolic demands to enhance oxygen delivery (Liu et al., 2013; Feng et al., 2014). However, in our study, multiple heatwave-exposed individuals exhibited lower resting oxygen consumption compared to control fish. Reduced *hba1* expression, when paired with thermal stress, may have contributed to this lower oxygen consumption observed in heatwave-exposed fish, as decreased oxygen transport capacity could reduce oxygen uptake and delivery to tissues (Liu et al., 2013). Alternatively, because hemoglobin synthesis and red blood cell production pathways require a substantial energetic investment (Chiabrando et al., 2014), reduced *hba1* expression may reflect metabolic reallocation away from oxygen transport toward other cellular maintenance pathways. Another potential explanation is that downregulation of *hba1* could reflect hemoglobin (Hb) isoform switching. Specifically, a study in red drum (*Sciaenops ocellatus*) showed up- or downregulation of specific Hb isoforms to increase their overall oxygen binding affinity without increasing the total Hb volume (Pan et al., 2017). This regulation may represent a mechanism for balancing oxygen delivery demands with the risk of oxidative stress, as elevated oxygen availability can increase the production of reactive oxygen species and oxidative damage in fish (McArley et al., 2020). While a final answer for the decrease of *hba1* in heatwave individuals remains elusive, this pattern may reflect a reorganization of oxygen transport related pathways, balancing oxygen delivery demands with the energetic costs of maintaining cellular function during repeated thermal stress.

### 4.3 Exposure to repeated heatwaves induces unique molecular changes

Repeated heatwave exposure produced a unique transcriptional profile compared to both control and single heatwave treatments. The multiple heatwave exposure was characterized by extensive changes in the regulation of metabolic and mitochondrial pathways. Genes associated with oxidative phosphorylation, mitochondrial translation, glycolytic metabolism, and lipid turnover were broadly upregulated, indicating increased energetic demand and enhanced mitochondrial activity during repeated thermal stress. Consistent with these differential expression patterns, WGCNA identified co-expression modules enriched for cellular respiration and ATP synthesis in multiple heatwave-exposed individuals. These patterns suggest that fish exposed to recurring MHWs may rely on cellular remodeling to maintain homeostasis across prolonged warming periods. Similar metabolic restructuring has been observed in the stone loach (*Triplophysa bleekeri*), where chronic warming induced extensive lipid energy remodeling across multiple tissues (Yuan et al., 2022). Further, temperature-induced bioenergetic shifts have been reported in juvenile mandarin fish (*Siniperca chuatsi*), where thermal exposure altered the expression of genes involved in oxidative phosphorylation and energy allocation (He et al., 2025). Our oxygen consumption data and gene network analyses further reflect this molecular restructuring. Although overall metabolic demand increased with temperature, multiple heatwave-exposed fish exhibited lower resting oxygen consumption at higher temperatures alongside an increased CT_MAX_. In accordance with these findings, WGCNA identified co-expression modules enriched for unfolded protein binding and the chaperonin containing T-complex, indicating the importance of protein folding regulation and protein homeostasis during repeated thermal stress. Together, this suggests that repeated heatwave exposure may induce cellular and physiological adjustments that optimize metabolic balance and improve upper thermal tolerance while simultaneously mitigating the high energetic costs of chronic thermal stress.

Repeated heatwave exposure also triggered complex reorganization of lipid metabolism pathways, which contrasted with the single heatwave response. Individuals exposed to a single heatwave showed a general suppression of lipid processing, particularly via the downregulation of genes associated with sphingolipid synthesis, fatty acid transport, and fatty acid elongation. Meanwhile, individuals exposed to multiple heatwaves showed upregulation of genes associated with lipid turnover, and downregulation of genes related to fatty acid β-oxidation. Rather than a contradiction, this concurrent activation of lipid turnover and suppression of catabolism may suggest that while fish are cycling lipids to alter membrane composition, individuals may also be actively restricting the use of these lipids as a primary fuel source. This strategy of structural maintenance and lipid preservation aligns with experiments in juvenile turbot (*Scophthalmus maximus*), where thermal stress altered sphingolipid and glycerophospholipid biosynthesis and metabolic pathways to drive membrane remodeling and maintenance of lipid homeostasis during thermal acclimation (Zhao et al., 2021). Furthermore, similar reductions in fatty acid β-oxidation pathways have been reported in largemouth bass (*Micropterus salmoides*) exposed to chronic heat stress, indicating reduced lipid catabolism and increased energy prioritization under prolonged thermal stress (Yan et al., 2025). Together, these patterns indicate that repeated MHW exposure may prompt a metabolic shift toward prioritizing structural membrane components and lipid conservation over immediate consumption.

Individuals exposed to multiple heatwaves revealed a complex regulation of ROS associated genes. ROS are generated as by-products of mitochondrial respiration and can increase in concentration as metabolic rates accelerate with warming in ectotherms (Cadenas, 1989). If left unchecked, the buildup of ROS can lead to severe damage of lipids, proteins, and DNA at the cellular scale (Bandyopadhyay et al., 1999). In the present study, we observed upregulation of phospholipid-hydroperoxide glutathione peroxidase (*GPx4*) in the multiple heatwave group (as compared to control individuals), which is consistent with its role in mitigating lipid peroxidation (Grim et al., 2011). Concurrently, xanthine dehydrogenase, a purine metabolic enzyme, was downregulated, potentially limiting ROS generation typically associated with purine metabolism (Harrison, 2002). When multiple heatwave-exposed fish were compared directly to the single heatwave-exposed individuals, pinfish exposed to recurring heatwaves showed significant upregulation of catalase (*cat*). This upregulation potentially indicates an enhanced antioxidant defense capacity during repeated thermal exposure to neutralize the accelerated generation of hydrogen peroxide at elevated temperatures (Loughland et al., 2022). Collectively, these findings suggest that repeated heatwaves induce coordinated regulation of ROS production and detoxification pathways to maintain cellular redox homeostasis.

### 4.4 Ecological implications of physiological plasticity

Overall, the molecular and physiological acclimation observed in juvenile pinfish likely contributes to the species’ ecological success in dynamic coastal environments. Pinfish exhibit a complex life history where adults spawn offshore, and larvae migrate into estuarine and nearshore habitats before eventually returning offshore as they mature (Darcy, 1985). Consequently, pinfish in early life stages are frequently exposed to varying environmental conditions. Moving away from shallow coastal habitats ultimately limits their exposure to the extreme, fluctuating environmental conditions characteristic of nearshore shallow systems. The ability to rapidly adjust to fluctuating temperatures may therefore be highly advantageous during development, particularly in shallow, coastal habitats. These findings match some theoretical expectations that suggest phenotypic plasticity during development will be favored when parents cannot predict the environments where the offspring will develop, and when juveniles are exposed to highly fluctuating environments (Uller, 2008).

In this study, acclimation was driven by a coordinated restructuring of critical molecular pathways, suggesting juvenile pinfish possess mechanisms to buffer environmental stochasticity. Previous work in this system demonstrated that juvenile pinfish exhibit greater transcriptional changes and a more prominent increase in routine metabolic rate compared to adults (Eaton et al., 2022). This heightened capacity for physiological plasticity in juveniles likely allows them to optimize performance and maintain energetic efficiency across a range of environmental conditions, potentially contributing to the abundance and persistence of pinfish across broad geographic ranges. As global sea surface temperatures continue to rise and extreme climate events become more frequent, this physiological flexibility may become critical in shaping the survival of the pinfish in coastal systems.

### 4.5 Conclusion

The aim of this study was to evaluate how exposure to repeated heatwaves during juvenile development impacts physiological and molecular responses to subsequent heatwaves in the pinfish. While studies have shown that repeated exposures to acute warming events can cause detrimental physiological consequences in aquatic ectotherms, pinfish showed that prior exposure to heatwaves can also lead to significant benefits. Individuals exposed to repeated heatwaves over six months showed lower metabolic demands, elevated CT_MAX_, and distinct gene expression patterns, which were divergent from those of individuals at control conditions. The results of this study highlight that repeated cycles of warming provided beneficial acclimation in this species, suggesting that phenotypic plasticity is a viable mechanism for pinfish to persist under increasingly variable thermal conditions. It is possible that similar mechanisms are operating in other broadly distributed ectotherms, but future work should continue to investigate the potential for beneficial acclimation to repeated thermal stress in other systems.

## Data availability

Oxygen consumption data, CT_MAX_ data, transcriptomic count data, and all bash and R scripts used to analyze these data will be made publicly available in a GitHub repository upon publication. Data can be provided to reviewers upon request. All raw sequence data has been deposited in NCBI’s SRA under BioProject PRJNA1484134 (embargoed until publication, reviewer links available upon request).

## Acknowledgements

We thank Lane Dominy, Jacob Samenuk, Savannah Britt, and members of the Bernal Lab for assistance with aquarium maintenance and fish feeding. Charles Benfer provided support with sample collection. Hannah Adkins and Logan Turner provided assistance with respirometry assays. We thank the staff of the University of Texas at Austin Genomic Sequencing and Analysis Facility for help with Tag-Seq library preparation and sequencing. Computational resources for transcriptomic analyses were provided by the Auburn University Easley Cluster.

## References

1. Alfonso-Prieto, M., Biarnés, X., Vidossich, P., Rovira, C., 2009. The molecular mechanism of the catalase reaction. J. Am. Chem. Soc. 131(33), 11751–11761. 10.1021/ja9018572

2. Alfonso, S., Gesto, M., Sadoul, B., 2021. Temperature increase and its effects on fish stress physiology in the context of global warming. J. Fish Biol. 98(6), 1496–1508. 10.1111/jfb.14599

3. Almehmadi, A., Ohyama, Y., Kaku, M., Alamoudi, A., Husein, D., Katafuchi, M., Mishina, Y., Mochida, Y., 2018. VWC2 Increases Bone Formation Through Inhibiting Activin Signaling. Calcif. Tissue Int. 103, 663–674. 10.1007/s00223-018-0462-9

4. Altay, M. F., Gregor, A., Braun, D., Rieubland, C., Gautschi, M., Hoigné E. P., Schiller, R., Keren, B., Afenjar, A., Martinez-Agosto, J. A., Rosenfeld, J. A., Zweier, C., 2025. Heterozygous loss of SRRM1 may be associated with neurodevelopmental phenotypes and anomalies in cell growth and neurite morphology. Eur. J. Hum. Genet. 34(2), 201–208. 10.1038/s41431-025-01966-y

5. Altschul, S. F., Gish, W., Miller, W., Myers, E. W., Lipman, D. J., 1990. Basic local alignment search tool. J. Mol. Biol. 215(3), 403–410. 10.1016/S0022-2836(05)80360-2

6. Ates, K. M., Wang, T., Moreland, T., Weeranan-Karmegam, R., Ma, M., Jeter, C., Anand, P., Wenzel, W., Kim, H.-G., Wolfe, L. A., Stephen, J., Adams, D. R., Markello, T., Tifft, C. J., Settlage, R., Gahl, W. A., Gonsalvez, G. B., Malicdan, M. C., Flanagan-Steet, H., Pan, Y. A., 2020. Deficiency in the endocytic adaptor proteins PHETA1/2 impairs renal and craniofacial development. Dis. Model. Mech.13(5), dmm041913. 10.1242/dmm.041913

7. Bandyopadhyay, U., Das, D., Banerjee, R. K., 1999. Reactive oxygen species: oxidative damage and pathogenesis. Curr. Sci. 77(5), 658–666. http://www.jstor.org/stable/24102839

8. Bari, S. M., Fuad, M., Hossain, M. J., Ahammad, I., Begum, M., Helal, M. M. U., 2025. A meta-analysis of public RNA-Seq data identifies conserved stress responses in rainbow trout. BMC Genom. 26, 999. 10.1186/s12864-025-12127-2

9. Bay, R. A., Palumbi, S. R., 2017. Transcriptome predictors of coral survival and growth in a highly variable environment. Ecol. Evol. 7(13), 4794–4803. 10.1002/ece3.2685

10. Becker, C. D., Genoway, R. G., 1979. Evaluation of the critical thermal maximum for determining thermal tolerance of freshwater fish. Environ. Biol. Fishes 4, 245–256. 10.1007/BF00005481

11. Beitinger, T. L., Bennett, W. A., McCauley, R. W., 2000. Temperature tolerances of north American freshwater fishes exposed to dynamic changes in temperature. Environ. Biol. Fishes 58(3), 237–275. 10.1023/A:1007676325825

12. Bennett, W. A., Beitinger, T. L., 1997. Temperature tolerance of the sheepshead minnow, *Cyprinodon variegatus*. Copeia 1997(1), 77–87. 10.2307/1447842

13. Bernal, M. A., Schunter, C., Lehmann, R., Lightfoot, D. J., Allan, B. J. M., Veilleux, H. D., Rummer, J. L., Munday, P. L., Timothy, R., 2020. Species-specific molecular responses of wild coral reef fishes during a marine heatwave. Sci. Adv. 6(12), eaay3423. 10.1126/sciadv.aay3423

14. Cadenas, E., 1989. Biochemistry of oxygen toxicity. Annu. Rev. Biochem. 58, 79–110. 10.1146/annurev.bi.58.070189.000455

15. Caldwell, D. K., 1957. The biology and systematics of the pinfish, *Lagodon rhomboides* (Linnaeus). Bull. Fla. State Mus. Biol. Sci. 2(6), 77–173. 10.58782/flmnh.gmrd7412

16. Camacho, C., Coulouris, G., Avagyan, V., Ma, N., Papadopoulos, J., Bealer, K., Madden, T. L., 2009. BLAST+: architecture and applications. BMC Bioinform. 10, 421. 10.1186/1471-2105-10-421

17. Chai, G., Mao, Y., Gong, J., Bi, S., Zhang, Y., Wu, J., Yang, L., Gao, T., Fu, H., Yu, C., Ren, C., Zhang, G., Zhu, X., Guan, X., Yu, H., Tang, C., Nie, Y., Yu, H., 2025. Homocysteine interferes with Ndufa1 leading to mitochondrial dysfunction through repression of the NAD+/Sirt1 pathway in the brain: a possible link between hyperhomocysteinemia and neurodegeneration. Cell Death Dis. 16, 499. 10.1038/s41419-025-07834-3

18. Chen, Y. S., Kozlov, G., Fakih, R., Yang, M., Zhang, Z., Kovrigin, E. L., Gehring, K., 2020. Mg2+-ATP Sensing in CNNM, a putative magnesium transporter. Struct. 28(3), 324–335.e4. 10.1016/j.str.2019.11.016

19. Chiabrando, D., Mercurio, S., Tolosano, E., 2014. Heme and erythropoiesis: more than a structural role. Haematol. 99(6), 973–983. 10.3324/haematol.2013.091991

20. Constantini, D., Monaghan, P., Metcalfe, N. B., 2014. Prior hormetic priming is costly under environmental mismatch. Biol. Lett. 10(2), 20131010. 10.1098/rsbl.2013.1010

21. Darcy, G. H., 1985. Synopsis of biological data on the pinfish, Lagodon rhomboides (Pisces: Sparidae). National Oceanic and Atmospheric Administration technical report NMFS 23 U.S. Department of Commerce, Washington, DC.

22. Desforges, J. E., Birnie-Gauvin, K., Jutfelt, F., Gilmour, K. M., Eliason, E. J., Dressler, T. L., McKenzie, D. J., Bates, A. E., Lawrence, M. J., Fangue, N., Cooke, S. J., 2023. The ecological relevance of critical thermal maxima methodology for fishes. J. Fish Biol. 102(5), 1000–1016. 10.1111/jfb.15368

23. Du, S. J., Li, H., Bian, Y., Zhong, Y., 2008. Heat-shock protein 90a1 is required for organized myofibril assembly in skeletal muscles of zebrafish embryos. Proc. Natl. Acad. Sci. U.S.A. 105(2), 554–559. 10.1073/pnas.0707330105

24. Eaton, K. M., Hallaj, A., Stoeckel, J. A., Bernal, M. A., 2022. Ocean warming leads to increases in aerobic demand and changes to gene expression in the pinfish (*Lagodon rhomboides*). Front. Ecol. Evol. 9, 809375. 10.3389/fevo.2021.809375

25. Eaton, K. M., Samenuk, J. E., Thaxton, L., Chaves, V., Bernal M. A., 2025. Broad thermal tolerance and high mitochondrial genetic connectivity in the pinfish (*Lagodon rhomboides*). J. Fish Biol. 106(3), 932–942. 10.1111/jfb.16015

26. Ege, R., Krogh, A., 1914. On the relation between the temperature and the respiratory exchange in fishes. Int. Rev. Gesamten Hydrobiol. Hydrogr. 7, 48–55. 10.1002/IROH.19140070105

27. Ellsworth, C. R., Chen, Z., Xiao, M. T., Qian, C., Wang, C., Khatun, M. S., Liu, S., Islamuddin, M., Maness, N. J., Halperin, J. A., Blair, R. V., Kolls, J. K., Tomlinson, S., Qin, X., 2024. Enhanced complement activation and MAC formation accelerates severe COVID-19. Cell. Mol. Life Sci. 81(1), 405. 10.1007/s00018-024-05430-w

28. Fabry, M. E., Kennan, R. P., Paszty, C., Costantini, F., Rubin, E. M., Gore, J. C., Nagel, R. L., 1996. Magnetic resonance evidence of hypoxia in a homozygous alpha-knockout of a transgenic mouse model for sickle cell disease. J. Clin. Investig. 98(11), 2450–2455. 10.1172/JCI119062

29. Fangue, N. A., Bennett, W. A., 2003. Thermal tolerance responses of laboratory-acclimated and seasonally acclimatized Atlantic stingray, *Dasyatis sabina*. Copeia 2003(2), 315–325. 10.1643/0045-8511(2003)003[0315:TTROLA]2.0.CO;2

30. Fangue, N. A., Hofmeister, M., Schulte, P. M., 2006. Intraspecific variation in thermal tolerance and heat shock protein gene expression in common killifish, *Fundulus heteroclitus*. J. Exp. Biol. 209(Pt 15), 2859–2872. 10.1242/jeb.02260

31. Fautin, D., Dalton, P., Incze, L. S., Leong, J.-A. C., Pautzke, C., Rosenberg, A., Sandifer, P., Sedberry, G., Tunnell Jr., J. W., Abbott, I., Brainard, R. E., Brodeur, M., Eldredge, L. G., Feldman, M., Moretzsohn, F., Vroom, P. S., Wainstein, M., Wolff, N., 2010. An overview of marine biodiversity in United States waters. PLoS One 5(8), e11914. 10.1371/journal.pone.0011914

32. Feder, M. E., Hofmann, G. E., 1999. Heat-shock proteins, molecular chaperones, and the stress response: evolutionary and ecological physiology. Annu. Rev. Physiol. 61, 243–282. 10.1146/annurev.physiol.61.1.243

33. Feng, J., Liu, S., Wang, X., Wang, R., Zhang, J., Jiang, Y., Li, C., Kaltenboeck, L., Li, J., Liu, Z., 2014. Channel catfish hemoglobin genes: identification, phylogenetic and syntenic analysis, and specific induction in response to heat stress. Comp. Biochem. Physiol. Part D Genom. Proteom. 9, 11–22. 10.1016/j.cbd.2013.11.002

34. Feng, S., Wang, H., Li, X., Li, W., Bai, Z., 2022. Gene identification and functional analysis of a D-type cyclin (CCND2) in freshwater pearl mussel (*Hyriopsis cumingii*). Mol. Biol. Rep. 49(7), 6601–6611. 10.1007/s11033-022-07501-2

35. Feng, Y.-T., Bethel, B. J., Tian, Y., Dong, C.-M., Liang, J., Yao, Y.-L., Yuan, J., Chen, Y., Chen, S.-J., Yang, Y., 2023. Marine heatwaves in the Gulf of Mexico 1983-2021: statistics, recent intensifications, and threats on coral reefs. Adv. Clim. Chang. Res. 14(4), 560–572. 10.1016/j.accre.2023.08.006

36. Fordyce, A. J., Ainsworth, T. D., Heron, S. F., Leggat, W., 2019. Marine heatwave hotspots in coral reef environments: physical drivers, ecophysiological outcomes, and impact upon structural complexity. Front. Mar. Sci. 6, 498. 10.3389/fmars.2019.00498

37. Frölicher, T. L., Fisher, E. M., Gruber, N., 2018. Marine heatwaves under global warming. Nat. 560, 360–364. 10.1038/s41586-018-0383-9

38. Fry, F. E., Hart, J. S., 1948. The relation of temperature to oxygen consumption in the goldfish. Biol. Bull. 94(1), 66–77.

39. Georgoulis, I., Feidantsis, K., Giantsis, I. A., Kakale, A., Bock, C., Pörtner, H. O., Sokolova, I. M., Michaelidis, B., 2021. Heat hardening enhances mitochondrial potential for respiration and oxidative defence capacity in the mantle of thermally stressed *Mytilus galloprovincialis*. Sci. Rep. 11, 17098. 10.1038/s41598-021-96617-9

40. Ghosh, S., Goswami, D., Dutta, R., Ghatak, D., De, R., 2024. A comprehensive pan-cancer analysis of cytochrome C oxidase assembly factor 1 (COA1) reveals instrumental role of mitochondrial protein assembly in cancer that modulates disease progression and prognostic outcome. Cell Biochem. Biophys. 82(3), 2533–2555. 10.1007/s12013-024-01366-x

41. Gillooly, J. F., Brown, J. H., West, G. B., Savage, V. M., Charnov, E. L., 2001. Effects of size and temperature on metabolic rate. Sci. 293(5538), 2248–2251. 10.1126/science.1061967

42. Gleason, L. U., Burton, R. S., 2015. RNA-seq reveals regional differences in transcriptome response to heat stress in the marine snail *Chlorostoma funebralis*. Mol. Ecol. 24(3), 610–627. 10.1111/mec.13047

43. Grim, J. M., Hyndman, K. A., Kriska, T., Girotti, A. W., Crockett, E. L., 2011. Relationship between oxidizable fatty acid content and level of antioxidant glutathione peroxidases in marine fish. J. Exp. Biol. 214(22), 3751–3759. 10.1242/jeb.058214

44. Grimmelpont, M., Milinkovitch, T., Dubillot, E., Lefrançois, C., 2023. Individual aerobic performance and anaerobic compensation in a temperate fish during a simulated marine heatwave. Sci. Total Environ. 863, 160844. 10.1016/j.scitotenv.2022.160844

45. Guppy, M., Withers, P., 1999. Metabolic depression in animals: physiological perspectives and biochemical generalizations. Biol. Rev. Camb. Philos. Soc. 74(1), 1–40. 10.1017/s0006323198005258

46. Guo, H., Whitehouse, L., Danzmann, R., Dixon, B., 2023. Effects of juvenile thermal preconditioning on the heat-shock, immune, and stress responses of rainbow trout upon a secondary thermal challenge. Comp. Biochem. Physiol. Part A Mol. Integr. Physiol. 280, 111413. 10.1016/j.cbpa.2023.111413

47. Harrison, R., 2002. Structure and function of xanthine oxidoreductase: where are we now? Free Radic. Biol. Med. 33(6), 774–797. 10.1016/s0891-5849(02)00956-5

48. He, J., Li, B., Chen, K., Deng, Z., Wang, S., Zhao, B., He, Y., 2025. Physiological and transcriptomic analyses reveal temperature-dependent regulation of stress response, protein synthesis and metabolic reprogramming in juvenile mandarin fish (*Siniperca chuatsi*) under simulated transport. Fish Physiol. Biochem. 51(5), 163. 10.1007/s10695-025-01581-0

49. Hilker, M., Schwachtje, J., Baier, M., Balazadeh, S., Bäurle, I., Geiselhardt, S., Hincha D. K., Kunze R., Mueller-Roeber, B., Rillig, M. C., Rolff, J., Romeis, T., Schmülling, T., Steppuhn, A., van Dongen, J., Whitcomb, S. J., Wurst, S., Zuther, E., Kopka, J., 2016. Priming and memory of stress responses in organisms lacking a nervous system. Biol. Rev. Camb. Philos. Soc. 91(4), 1118–1133. 10.1111/brv.12215

50. Hoffman, A. J., Finger Jr., J. W., Wada, H., 2018. Early stress priming and the effects on fitness-related traits following an adult stress exposure. J. Exp. Zool. 329, 323–330. 10.1002/jez.2190

51. Hrizo, S. L., Fisher, I. J., Long, D. R., Hutton, J. A., Liu, Z., Palladino, M. J., 2013. Early mitochondrial dysfunction leads to altered redox chemistry underlying pathogenesis of TP1 deficiency. Neurobiol. Dis. 54, 289–296. 10.1016/j.nbd.2012.12.020

52. Ikram, F., Ackermann, S., Kahlert, Y., Volland, R., Roels, F., Engesser, A., Hertwig, F., Kocak, H., Hero, B., Dreidax, D., Henrich, K.-O., Berthold, F., Nürnberg, P., Westermann, F., Fischer, M., 2016. Transcription factor activating protein 2 beta (TFAP2B) mediates noradrenergic neuronal differentiation in neuroblastoma. Mol. Oncol. 10(2), 344–359. 10.1016/j.molonc.2015.10.020

53. IPCC (Intergovernmental Panel on Climate Change), 2021. Summary for Policymakers, in: Masson-Delmotte, V., Zhai, P., Pirani, A., Connors, S. L., Péan, C., Berger, S., Caud, N., Chen, Y., Goldfarb, L, Gomis, M. I., Huang, M., Leitzell, K., Lonnoy, E., Matthews, J. B. R., Maycock, T. K., Waterfield, T., Yelekçi, O., Yu, R., Zhou B. (Eds), Climate change 2021: the physical science basis. Contribution of working group I to the sixth assessment report of the Intergovernmental Panel on Climate Change. Cambridge University Press, Cambridge, UK, pp. 3–35.

54. IPCC (Intergovernmental Panel on Climate Change), 2023. Sections, in: Core Writing Team, Lee, H., Romero, J. (Eds), Climate Change 2023: Synthesis Report. Contribution of working groups I, II, and III to the sixth assessment report of the Intergovernmental Panel on Climate Change. Intergovernmental Panel on Climate Change, Geneva, Switzerland, pp. 35–115.

55. Jennings, M. J., Hathazi, D., Nguyen, C. D. L., Munro, B., Münchberg, U., Ahrends, R., Schenck, A., Eidhof, E., Freier, E., Synofzik, M., Horvath, R., Roos, A., 2021. Intracellular lipid accumulation and mitochondrial dysfunction accompanies endoplasmic reticulum stress caused by loss of the co-chaperone DNAJC3. Front. Cell Dev. Biol. 9, 710247. 10.3389/fcell.2021.710247

56. Kumari, K., Khare, A., Dange, S., 2014. The applicability of oxidative stress biomarkers in assessing chromium induced toxicity in the fish *Labeo rohita*. BioMed Res. Int. 2014, 782493. 10.1155/2014/782493

57. Kusano, T., Ehirchiou, D., Matsumura, T., Chobaz, V., Nasi, S., Castelblanco, M., So, A., Lavanchy, C., Acha-Orbea, H., Nishino, T., Okamoto, K., Busso, N., 2019. Targeted knock-in mice expressing the oxidase-fixed form of xanthine oxidoreductase favor tumor growth. Nat. Commun. 10, 4904. 10.1038/s41467-019-12565-z

58. Langfelder, P., Horvath, S., 2008. WGCNA: an R package for weighted correlation network analysis. BMC Bioinform. 9, 559. 10.1186/1471-2105-9-559

59. Langfelder, P., Horvath, S., 2012. Fast R functions for robust correlations and hierarchical clustering. J. Stat. Softw. 46(11), 1–17.

60. Langmead, B., Salzberg, S., 2012. Fast gapped-read alignment with Bowtie 2. Nat. Methods 9(4), 357–359. 10.1038/nmeth.1923

61. Leggat, W. P., Camp, E. F., Sugget, D. J., Heron, S. F., Fordyce, A. J., Gardner, S., Deakin, L., Turner, M., Beeching, L. J., Kuzhiumparambil, U., Eakin, C. M., Ainsworth T. D., 2019. Rapid coral decay is associated with marine heatwave mortality events on reefs. Curr. Biol. 29(16), 2723–2730. 10.1016/j.cub.2019.06.077

62. Lemoine, N. P., Burkepile, D. E., 2012. Temperature-induced mismatches between consumption and metabolism reduce consumer fitness. Ecol. 93(11), 2483–2489. 10.1890/12-0375.1

63. Li, K., Zhang, J., Li, K., Chen, H., Deng, W., Rao, W., Geng, M., Zheng, Y., Wei, X., Yang, J., 2025. CTRP9 engages AdipoR1 and promotes T cell glycolysis and immunity. EMBO Rep. 26(24), 6437–6459. 10.1038/s44319-025-00640-0

64. Lin, D., Yu, J., Lin, L., Ou, Q., Quan, H., 2023. MRPS6 modulates glucose-stimulated insulin secretion in mouse islet cells through mitochondrial unfolded protein response. Sci. Rep. 13, 16173. 10.1038/s41598-023-43438-7

65. Lin, W., Zhu, C., Hong, J., Zhao, L., Jilg, N., Fusco, D. N., Schaefer, E. A., Brisac, C., Liu, X., Peng, L. F., Xu, Q., Chung, R. T., 2015. The spliceosome factor SART1 exerts its anti-HCV action through mRNA splicing. J. Hepatol. 62(5), 1024-1032. 10.1016/j.jhep.2014.11.038

66. Liu, S., Wang, X., Sun, F., Zhang, J., Feng, J., Liu, H., Rajendran, K. V., Sun, L., Zhang, Y., Jiang, Y., Peatman, E., Kaltenboeck, L., Kucuktas, H., Liu, Z., 2013. RNA-Seq reveals expression signatures of genes involved in oxygen transport, protein synthesis, folding, and degradation in response to heat stress in catfish. Physiol. Genom. 45(12), 462–476. 10.1152/physiolgenomics.00026.2013

67. Logan, C. A., Somero, G. N., 2010. Transcriptional responses to thermal acclimation in the eurythermal fish *Gillichthys mirabilis* (Cooper 1864). Am. J. Physiol.-Regulat., Integr. Comp. Physiol. 299(3), R843–R852. 10.1152/ajpregu.00306.2010

68. Logan, C. A., Somero, G. N., 2011. Effects of thermal acclimation on transcriptional responses to acute heat stress in the eurythermal fish *Gillichthys mirabilis* (Cooper). Am. J. Physiol.-Regulat., Integr. Comp. Physiol. 300(6), R1373–R1383. 10.1152/ajpregu.00689.2010

69. Lohman, B. K., Weber, J. N., Bolnick, D. I., 2016. Evaluation of TagSeq, a reliable low-cost alternative for RNAseq. Mol. Ecol. Resour. 16(6), 1315–1321. 10.1111/1755-0998.12529

70. Loughland, I., Lau, G. Y., Jolly, J., Seebacher, F., 2022. Rates of warming impact oxidative stress in zebrafish (*Danio rerio*). J. Exp. Biol. 225(6), jeb243740. 10.1242/jeb.243740

71. Love, M. I., Huber, W., Anders, S., 2014. Moderated estimation of fold change and dispersion for RNA-seq data with DESeq2. Genome Biol. 15(12), 550. 10.1186/s13059-014-0550-8

72. Mardakheh, F. K., Self, A., Marshall, C. J., 2016. RHO binding to FAM65A regulates Golgi reorientation during cell migration. J. Cell Sci. 129(224), 4466–4479. 10.1242/jcs.198614

73. Marshall, D. A., Coxe, N. C., La Peyre, M. K., Walton, W. C., Rikard, F. S., Pollack, J. B., Kelly, M. W., La Peyre, J. F., 2021. Tolerance of northern Gulf of Mexico eastern oysters to chronic warming at extreme salinities. J. Therm. Biol. 100, 103072. 10.1016/j.jtherbio.2021.103072

74. Martin, M., 2011. Cutadapt removes adapter sequences from high-throughput sequencing reads. EMBnet J. 17(1), 10–12. 10.14806/ej.17.1.200

75. Marzonie, M. R., Bay, L. K., Bourne, D. G., Hoey, A. S., Matthews, S., Nielsen, J. J. V., Harrison, H. B., 2023. The effects of marine heatwaves on acute heat tolerance in corals. Glob. Chang. Biol. 29, 404–416. 10.1111/gcb.16473

76. McArley, T. J., Sandblom, E., Herbert, N. A., 2020. Fish and hyperoxia – From cardiorespiratory and biochemical adjustments to aquaculture and ecophysiology implications. Fish Fish. 22(2), 324–355. 10.1111/faf.12522

77. Mendieta-Serrano, M. A., Schnabel, D., Lomelí, H., Salas-Vidal, E., 2015. Spatial and temporal expression of zebrafish glutathione peroxidase 4 a and b genes during early embryo development. Gene Expr. Patterns 19(1-2), 98–107. 10.1016/j.gep.2015.08.003

78. Meyer, E., Aglyamova, G. V., Matz, M. V., 2011. Profiling gene expression responses of coral larvae (Acropora millepora) to elevated temperature and settlement inducers using a novel RNA-Seq procedure. Mol. Ecol. 20(17), 3599–3616. 10.1111/j.1365-294x.2011.05205.x

79. Miinalainen, I. J., Schmitz, W., Huotari, A., Autio, K. J., Soininen, R., Ver Loren van Themaat, E., Baes, M., Herzig, K.-H., Conzelmann, E., Hiltunen, J. K., 2009. Mitochondrial 2,4-dienoyl-CoA reductase deficiency in mice results in severe hypoglycemia with stress intolerance and unimpaired ketogenesis. PLoS Genet. 5(7), e1000543. 10.1371/journal.pgen.1000543

80. Moyano, M., Candebat, C., Ruhbaum, Y., Álvarez-Fernández, S., Claireaux, G., Zambonino-Infante, J.-L., Peck, M. A., 2017. Effects of warming rate, acclimation temperature and ontogeny on the critical thermal maximum of temperate marine fish larvae. PLoS One 12(7), e0179928. 10.1371/journal.pone.0179928

81. Mukai, T., Egawa, M., Takeuchi, T., Yamashita, H., Kusudo, T., 2017. Silencing of FABP1 ameliorates hepatic steatosis, inflammation, and oxidative stress in mice with nonalcoholic fatty liver disease. FEBS Open Bio 7(7), 1009–1016. 10.1002/2211-5463.12240

82. Munday, P. L., Jones, G. P., Pratchett, M. S., Williams, A. J., 2008. Climate change and the future for coral reef fishes. Fish Fish. 9(3), 261–285. 10.1111/j.1467-2979.2008.00281.x

83. NOAA National Data Buoy Center, 1971. Meteorological and oceanographic data collected from the National Data Buoy Center Coastal-Marine Automated Network (C-MAN) and moored (weather) buoys [dataset]. NOAA National Centers for Environmental Information, Asheville, NC.

84. Nelson, J. A., Stallings, C. D., Landing, W. M., Chanton, J., 2013. Biomass transfer subsidizes nitrogen to offshore food webs. Ecosyst. 16(6), 1130–1138. 10.1007/s10021-013-9672-1

85. Ohbayashi, N., Shibayama, M., Kurotaki, Y., Imanishi, M., Fujimori, T., Itoh, N., Takada, S., 2002. FGF18 is required for normal cell proliferation and differentiation during osteogenesis and chondrogenesis. Genes Dev. 16(7), 870–879. 10.1101/gad.965702

86. Oliver, E. C. J., Donat, M. G., Burrows, M. T., Moore, P. J., Smale, D. A., Alexander, L. V., Benthuysen, J. A., Feng, M., Sen Gupta, A., Hobday, A. J., Holbrook, N. J., Perkins-Kirkpatrick, S. E., Scannell, H. A., Straub, S. C., Wernberg, T., 2018. Longer and more frequent marine heatwaves over the past century. Nat. Commun. 9, 1324. 10.1038/s41467-018-03732-9

87. Perutz, M. F., 1970. Stereochemistry of cooperative effects in haemoglobin: haem-haem interaction and the problem of allostery. Nat. 228(5273), 726–739. 10.1038/228726a0

88. Pörtner, H. O., 2001. Climate change and temperature-dependent biogeography: oxygen limitation of thermal tolerance in animals. Naturwissenschaften 88(4), 137–146. 10.1007/s001140100216

89. Quintens, R., Singh, S., Lemaire, K., De Bock, K., Granvik, M., Schraenen, A., Vroegrijk, I. O. C. M., Costa, V., Van Noten, P., Lambrechts, D., Lehnert, S., Van Lommel, L., Thorrewz, L., De Fauder, G., Romijn, J. A., Shelton, J. M., Scorrano, L., Lijnen, H. R., Voshol, P. J., Carmeliet, P., Mammen, P. P. A., Schuit, F., 2013. Mice deficient in the respiratory chain gene cox6a2 are protected against high-fat diet-induced obesity and insulin resistance. PLoS One 8(2), e56719. 10.1371/journal.pone.0056719

90. R Core Team, 2024. R: A language and environment for statistical computing. R Foundation for Statistical Computing, Vienna, Austria. https://www.R-project.org/

91. Rahman, M. M., Lee, Y. D., Baek, H. J., 2021. Acclimation temperature influences the critical thermal maxima (CTmax) of red-spotted grouper. Fish. Aquat. Sci. 24(7), 235–242. 10.47853/FAS.2021.e24

92. Schwarzbaum, P. J., Schachter, J., Bredeston, L. M., 2022. The broad range di- and tri-nucleotide exchanger SLC35B1 displays asymmetrical affinities for ATP transport across the ER membrane. J. Biol. Chem. 298(4), 101537. 10.1016/j.jbc.2021.101537

93. Sergeeva, O. A., Chen, B., Haase-Pettingell, C., Ludtke, S. J., Chiu, W., King, J. A., 2013. Human CCT4 and CCT5 chaperonin subunits expressed in *Escherichia coli* form biologically active homo-oligomers. J. Biol. Chem. 288(24), 17734–17744. 10.1074/jbc.M112.443929

94. Shi, H., Wang, L., Luo, J., Liu, J., Loor, J. J., Liu, H., 2019. Fatty acid elongase 7 (ELOVL7) plays a role in the synthesis of long-chain unsaturated fatty acids in goat mammary epithelial cells. Anim. 9(6), 389. 10.3390/ani9060389

95. Smith, K. E., Burrows, M. T., Hobday, A. J., King, N. G., Moore, P. J., Sen Gupta, A., Thomsen, M. S., Wernberg, T., Smale, D. A., 2023. Biological impacts of marine heatwaves. Annu. Rev. Mar. Sci. 15, 119–145. 10.1146/annurev-marine-032122-121437

96. Somero, G. N., 2020. The cellular stress response and temperature: function, regulation, and evolution. J. Exp. Zool. Part A Ecol. Integr. Physiol. 333(6), 379–397. 10.1002/jez.2344

97. Sørensen, J. G., Kristensen, T. N., Loeschcke, V., 2003. The evolutionary and ecological role of heat shock proteins. Ecol. Lett. 6(11), 1025–1037. 10.1046/j.1461-0248.2003.00528.x

98. Springer, S., 1957. Some observations of the behavior of schools of fishes in the Gulf of Mexico and adjacent waters. Ecol. 38, 166–171. 10.2307/1932154

99. Stallings, C. D., Koenig, C. C., 2011. Faunal communities of the Big Bend seagrass meadows. FWC State Wildlife Grants Initiative Final Report 08007. Florida Fish and Wildlife Conservation Commission, Tallahassee, Florida.

100. Strader, R. N., Dowd, S. C., Blawas, C., Mahoney, R. D., Patetta, N. C., Leslie, J., Nye, J. A., 2023. Climate variability hypothesis is partially supported in thermal limits of juvenile Northwest Atlantic coastal fishes. J. Fish Biol. 103(6), 1452–1462. 10.1111/jfb.15533

101. Svendsen, M. B. S., Bushnell, P. G., Steffensen, J. F., 2016. Design and setup of intermittent-flow respirometry system for aquatic organisms. J. Fish Biol. 88(1), 25–50. 10.1111/jfb.12797

102. Talwar, D., Miller, C. G., Grossmann, J., Szyrwiel, L., Schwecke, T., Demichev, V., Drazic, A.-M. M., Mayakonda, A., Lutsik, P., Weith, C., Milsom, M. D., Müller-Decker, K., Mülleder, M., Ralser, M., Dick, T. P., 2023. The GAPDH redox switch safeguards reductive capacity and enables survival of stressed tumour cells. Nat. Metab. 5, 660–676. 10.1038/s42255-023-00781-3

103. Thompson, B. J., Bhansali, R., Diebold, L., Cook, D. E., Stolzenburg, L., Casagrande, A. S., Besson, T., Leblond, B., Désiré, L., Malinge, S., Crispino, J. D., 2015. DYRK1A controls the transition from proliferation to quiescence during lymphoid development by destabilizing Cyclin D3. J. Exp. Med. 212(6), 953–970. 10.1084/jem.20150002

104. Uller, T., 2008. Developmental plasticity and the evolution of parental effects. Trends Ecol. Evol. 23(8), 432–438. 10.1016/j.tree.2008.04.005

105. Van Wert, J. C., Birnie-Gauvin, K., Gallagher, J., Hardison, E. A., Landfield, K., Burkepile, D. E., Eliason, E. J., 2024. Despite plasticity, heatwaves are costly for a coral reef fish. Sci. Rep. 14, 13320. 10.1038/s41598-024-63273-8

106. Verberk, W. C. E. P., Bartolini, F., Marshall, D. J., Pörtner, H. O., Terblanche, J. S., White, C. R., Giomi, F., 2016. Can respirometry physiology predict thermal niches? Ann. N. Y. Acad. Sci. 1365(1), 73–88. 10.1111/nyas.12876

107. Wang, J., Lee, J. E., Riemondy, K., Yu, Y., Marquez, S. M., Lai, E. C., Yi, R., 2020. XPO5 promotes primary miRNA processing independently of RanGTP. Nat. Commun. 11(1), 1845. 10.1038/s41467-020-15598-x

108. Williford, D., Anderson, J., 2025. Assessing long-term changes to estuarine benthic communities in the northwestern Gulf of Mexico. Estuar. Coasts 48(4), 85. 10.1007/s12237-025-01523-2

109. Wittmann, A., Grimm, M. O. W., Scherthan, H., Horsch, M., Beckers, J., Fuchs, H., Gailus-Durner, V., Hrabě de Angelis, M., Ford, S. J., Burton, N. C., Razansky, D., Trümbach, D., Aichler, M., Walch, A. K., Calzada-Wack, J., Neff, F., Wurst, W., Hartmann, T., 2016. Sphingomyelin synthase 1 is essential for male fertility in mice. PLoS One 11(10), e0164298. 10.1371/journal.pone.0164298

110. Wood, C. M., McDonald, D. G., 1997. Global warming: implications for freshwater and marine fish. Cambridge University Press, Cambridge, UK.

111. Wood, S. N., 2011. Fast stable restricted maximum likelihood and marginal likelihood estimation of semiparametric generalized linear models. J. R. Stat. Soc. Ser. B 73(1), 3–36. 10.1111/j.1467-9868.2010.00749.x

112. Wright, R. M., Aglyamova, G. V., Meyer, E., Matz, M. V., 2015. Gene expression associated with white syndromes in a reef building coral, Acropora hyacinthus. BMC Genom. 16, 371. 10.1186/s12864-015-1540-2

113. Xia, C., Lou, B., Fu, Z., Mohsen, A. W., Shen, A. L., Vockley, J., Kim, J.-J. P., 2021. Molecular mechanism of interactions between ACAD9 and binding partners in mitochondrial respiratory complex I assembly. iScience 24(10), 103153. 10.1016/j.isci.2021.103153

114. Xu, S., Shen, Y., Zhao, Z., Mai, K., Ai, Q., 2025. The role of ancient ubiquitous protein 1 (Aup1) in regulation hepatic lipid droplet levels, endoplasmic reticulum stress, and inflammation in zebrafish (*Danio rerio*). BBA Mol. Cell Biol. Lipids 1870(6), 159643. 10.1016/j.bbalip.2025.159643

115. Yagita, Y., Shinohara, K., Abe, Y., Nakagawa, K., Al-Owain, M., Alkuraya, F. S., Fujiki, Y., 2017. Deficiency of a retinal dystrophy protein, acyl-CoA binding domain-containing 5 (ACBD5), impairs peroxisomal β-oxidation of very-long-chain fatty acid. J. Biol. Chem. 292(2), 691–705. 10.1074/jbc.m116.760090

116. Yan, H., Du, J., Li, S., Lei, C., Zhu, T., Han, L., Song, H., 2025. Chronic heat stress is capable of reducing the growth performance, causing damage to the liver structure, and altering the liver glucose metabolism and lipid metabolism in largemouth bass (*Micropterus salmoides* L.). Fish Physiol. Biochem. 51(1), 24. 10.1007/s10695-024-01416-4

117. Yan, Y., Krecke, K. N., Bapat, A. S., Yang, T., Lopresti, M. W., Mashek, D. G., Kelekar, A., 2021. Phosphatase PHLPP2 regulates the cellular response to metabolic stress through AMPK. Cell Death Dis. 12, 904. 10.1038/s41419-021-04196-4

118. Yu, B., Yuan, C., Chen, J., Zhou, Z., Zhang, Y., Su, M., Wei D., Wu, P., 2024. TMAO induces pyroptosis of vascular endothelial cells and atherosclerosis in ApoE−/− mice via MBOAT2-mediated endoplasmic reticulum stress. BBA Mol. Cell Biol. Lipids 1869(8), 159559. 10.1016/j.bbalip.2024.159559

119. Yuan, D., Wang, H., Liu, X., Wang, S., Shi, J., Cheng, X., Gu, H., Xiao, S., Wang, Z., 2022. High temperature induced metabolic reprogramming and lipid remodeling in a high-altitude fish species, Triplophysa bleekeri. Front. Mar. Sci. 9, 1017142. 10.3389/fmars.2022.1017142

120. Zhang, D., Beck, B. H., Mohammed, H., Zhao, H., Thongda, W., Ye, Z., Zeng, Q., Shoemaker, C. A., Fuller, S. A., Peatman, E., 2018. l-rhamnose-binding lectins (RBLs) in Nile tilapia, *Oreochromis niloticus*: Characterization and expression profiling in mucosal tissues. Fish Shellfish Immunol. 72, 426–435. 10.1016/j.fsi.2017.11.015

121. Zhang, L., Huang, X., Meng, Z., Dong, B., Shiah, S., Moore, D. D., Huang, W., 2009a. Significance and mechanism of CYP7a1 gene regulation during the acute phase of liver regeneration. Mol. Endocrinol. 23(2), 137–145. 10.1210/me.2008-0198

122. Zhang, L., Smyth, D., Al-Khalaf, M., Blet, A., Du, Q., Bernick, J., Gong, M., Chi, X., Oh, Y., Roba-Oshin, M., Coletta, E., Feletou, M., Gramolini, A. O., Kim, K.-H., Coutinho, T., Januzzi Jr., J. L., Tyl, B., Ziegler, A., Liu, P. P., 2022. Insulin-like growth factor-binding protein-7 (IGFBP7) links senescence to heart failure. Nat. Cardiovasc. Res. 1(12), 1195–1214. 10.1038/s44161-022-00181-y

123. Zhang, X., Chang, X., Deng, J., Li, C., Li, Y., Zheng, Y., Yang, R., Xu, X., Yan, W., Zhang, F., Xia, Y., Zhao, H., Xing, P., Guo, G., Ding, F., Tao, L., Wang, S., 2025. Decreased Mrpl42 expression exacerbates myocardial ischemia and reperfusion injury by inhibiting mitochondrial translation. Cell. Signal. 125, 111482. 10.1016/j.cellsig.2024.111482

124. Zhang, Y., Li, X., Qi, J., Wang, J., Liu, X., Zhang, H., Lin, S.-C., Meng, A., 2009b. Rock2 controls TGFβ signaling and inhibits mesoderm inducting in zebrafish embryos. J. Cell Sci. 122(Pt 13), 2197–2207. 10.1242/jcs.040659

125. Zhao, T., Ma, A., Yang, S., Huang, Z., 2021. Integrated metabolome and transcriptome analyses revealing the effects of thermal stress on lipid metabolism in juvenile turbot *Scophthalmus maximus*. J. Therm. Biol. 99, 102937. 10.1016/j.jtherbio.2021.102937

