## Supplementary material for "Repeated heatwave exposure increases thermal tolerance and modifies liver gene expression in a marine fish (*Lagodon rhomboides*)": Table S1

**Table S1.** Classification of treatment-associated modules based on module eigengene expression patterns.

| Classification | Module name | Directionality of average change | Relevant GO annotations |
| --- | --- | --- | --- |
| Heatwave responsive | blue | low expression at elevated temperatures | mRNA processing, spliceosomal complex |
|  | grey60 | low expression at elevated temperatures | - |
|  | darkmagenta | low expression at elevated temperatures | protein N-linked glycosylation, oligosaccharyltransferase complex |
|  | lightgreen | high expression at elevated temperatures | ATP biosynthetic process, cellular respiration, mitochondrion, electron transfer activity |
| Single heatwave unique | darkolivegreen | unique low expression in single heatwave-exposed fish | positive regulation of metabolic process, positive regulation of cell population proliferation, growth factor binding |
|  | yellowgreen | unique high expression in single heatwave-exposed fish | - |
| Multiple heatwave unique | skyblue3 | unique high expression in multiple heatwave-exposed fish | negative regulation of gene expression, negative regulation of metabolic process |
| Multiple heatwave enhanced | darkturquoise | low expression in single heatwave-exposed fish, further diminished expression in multiple heatwave-exposed fish | - |
|  | red | high expression in single heatwave-exposed fish, further increased expression in multiple heatwave-exposed fish | chaperonin-containing-T-complex, ATP hydrolysis activity, unfolded protein binding |
| Multiple heatwave mediated | darkgreen | high expression in control fish, low expression in single heatwave-exposed fish, intermediate expression in multiple heatwave-exposed fish | neurotransmitter transport, alkanesulfonate transmembrane transport |
|  | darkred | high expression in control fish, low expression in single heatwave-exposed fish, intermediate expression in multiple heatwave-exposed fish | - |
|  | brown | low expression in control fish, high expression in single-heatwave exposed fish, intermediate expression in multiple heatwave-exposed fish | L-leucine binding |
|  | cyan | low expression in control fish, high expression in single-heatwave exposed fish, intermediate expression in multiple heatwave-exposed fish | - |
|  | lightcyan | low expression in control fish, high expression in single-heatwave exposed fish, intermediate expression in multiple heatwave-exposed fish | - |
